# Untargeted metabolomics reveals shared and divergent molecular changes during Bambara groundnut dehulling and malting

**DOI:** 10.64898/2026.12.10.772850

**Authors:** Alejandro Mendoza Cantu, Motseoa Mariam Lephatsi, Yusuf Abass Aleshinloye, Maserufe Faith Phahlane, Oluwaseun Peter Bamidele, Ntakadzeni Edwin Madala, Ndiko Ludidi, Fidele Tugizimana, Wout Bittremieux, Julia M. Gauglitz

## Abstract

Bambara groundnut (*Vigna subterranea*) is an underutilized African legume valued for its climate resilience and high protein content. While processing techniques like dehulling and malting are widely used to improve digestibility and nutritional quality, their effects on the metabolome beyond phenolic compounds remain largely unknown. We used untargeted mass spectrometry-based metabolomics, molecular networking, and *in silico* annotation to compare dehulling and malting across red, cream, and brown varieties. The processing method emerged as the primary driver of chemical variation, surpassing variety differences. Approximately three-quarters of annotated metabolic changes (218 of 295) were shared between treatments, consistent with their common 20-hour soaking step, which consistently induced bioactive isoflavonoids, including prenylated forms. Distinctly, dehulling removed testa tannins and flavonols, whereas malting enriched peptides, glycerophospholipids, and isoflavone glycosides. Varietal differences primarily influenced the kinetics of these changes: the red variety lost flavonols predominantly during dehulling, whereas the brown variety lost anthocyanins and flavonol glycosides mainly during germination. Crucially, malting introduced a fungal signature enriched in aflatoxin biosynthesis pathways linked to *Aspergillus flavus*. Putative mycotoxins, including aflatoxin B1, O-methylsterigmatocystin, and α-cyclopiazonic acid, were annotated across all malted samples but were entirely absent in control and dehulled samples. Public metabolomics database searches attributed these features to *Aspergillus* section Flavi. These findings highlight critical processing trade-offs between antinutrient reduction, flavonoid retention, and mycotoxin contamination risks, underscoring the necessity for targeted safety testing in malted Bambara groundnut products.

## 1. Introduction

Bambara groundnut (*Vigna subterranea* (L.) Verdc.), a member of the Fabaceae family, is a legume native to sub-Saharan Africa. It is cultivated predominantly by smallholder farmers and has been introduced to Southeast Asia and Brazil (El Bilali et al., 2024; Maphosa et al., 2022). The crop has attracted increasing research interest due to its drought tolerance and high nutritional value, particularly its protein content of 18–26% (Maphosa et al., 2022; Mayes et al., 2019). These agronomic and nutritional traits position Bambara groundnut as a promising crop for improving food and nutritional security across sub-Saharan Africa (Mayes et al., 2019). Typically cultivated as landraces, mixtures of inbred lines that local communities may have maintained for thousands of generations (Mayes et al., 2019), the crop exhibits wide variation in seed coat (testa) color. This coloration stems primarily from flavonoids localized in the testa, especially anthocyanins and proanthocyanidins (condensed tannins) (Lepiniec et al., 2006; Okafor et al., 2022). Although it ranks third among African legumes in production and consumption behind groundnut and cowpea (Maphosa et al., 2022), Bambara groundnut remains underutilized (Mubaiwa et al., 2017).

The limited adoption of Bambara groundnut as a staple food is largely attributed to processing bottlenecks, such as the hard-to-cook seed requiring 3–4 h of boiling (Mubaiwa et al., 2017). A survey in semi-arid Zimbabwe identified extended cooking duration, milling difficulty, and high firewood and water consumption as key constraints to its utilization (Mubaiwa et al., 2018). Furthermore, the seed contains compounds with antinutritional properties, such as tannins, phytate, and trypsin inhibitors, which reduce protein digestibility and mineral bioavailability (Mubaiwa et al., 2017; Salim et al., 2023). To mitigate these issues, processing strategies such as dehulling, fermentation, and malting have been evaluated for their efficacy in reducing cooking time and improving nutritional quality (Oladimeji & Adebo, 2024; Tee et al., 2023). Dehulling removes the flavonoid-rich testa, leaving only the cotyledons (the seed’s storage tissue), and markedly reduces total phenolic content (Okafor et al., 2022). Fermentation, in contrast, reduces antinutrient levels and increases protein digestibility (Tee et al., 2023). Malting, the controlled germination of seeds followed by drying, activates endogenous enzymes and metabolic processes that can alter the nutritional and phytochemical composition of the seed (Oladimeji & Adebo, 2024) For the red, cream, and brown Bambara groundnut varieties investigated in the present study, dehulling and malting have been shown to decrease phytic acid and oxalate levels while improving protein digestibility (Mashau et al., 2025) and malting has additionally resulted in an increase in total phenolic and flavonoid content (Mashau et al., 2026).

Untargeted liquid chromatography-tandem mass spectrometry (LC-MS/MS)-based metabolomics comprehensively profiles chemical space by simultaneously detecting thousands of molecular features (Alseekh et al., 2021). This broad analytical coverage enables the characterization of processing-induced changes in nutrients, phenolics, and antinutrients, while also enabling the discovery of unintended compounds outside targeted panels, such as microbial metabolites. Untargeted LC-MS investigations in Bambara groundnut have previously characterized the raw seeds across landraces and geographic origins (Goku et al., 2026; Tsamo et al., 2018), as well as processed flours from the varieties studied here (Mashau et al., 2026). However, feature annotation in these efforts relied primarily on manual database matching and focused narrowly on phenolic fractions, whereas complementary gas chromatography-mass spectrometry (GC-MS) studies have targeted volatile and lipophilic profiles (Adebiyi et al., 2021).

Advanced computational metabolomics tools substantially enhance annotation capabilities and data organization and interpretation. Molecular networking organizes molecular features into structurally related families based on MS/MS spectral similarity (Nothias et al., 2020), while *in silico* tools such as SIRIUS predict molecular formulas, chemical structures, and classes for unannotated features (Dührkop et al., 2019, 2021). Furthermore, searching spectra against public repositories can link detected features to their biological source organisms (Wang et al., 2020; Zuffa et al., 2024). In this study, we applied untargeted LC-MS/MS metabolomics integrated with an *in silico* annotation pipeline to elucidate how dehulling and malting dynamically alter the metabolome of three Bambara groundnut varieties varying in seed coat color (red, cream, and brown). We sought to resolve shared versus process-specific metabolic alterations, identify affected chemical classes, and evaluate differential varietal responses. Unexpectedly, this untargeted approach also revealed a distinct fungal metabolic signature in malted samples, which we further characterized via public spectral repository matching.

## 2. Materials and methods

### 2.1 Sample material, processing, and extraction

Bambara groundnut (*Vigna subterranea*) seeds were purchased as a single composite lot from a local market in Thohoyandou, Limpopo, South Africa, and manually sorted by seed coat color into red, cream, and brown varieties. Processing was conducted at the Department of Food Science and Technology, University of Venda. Control seeds were milled raw without pretreatment. For dehulling, seeds were soaked in water for 20 h, manually dehulled, and dried at 70 °C for 14 h. For malting, seeds were soaked for 20 h, germinated at 28 °C for 120 h, and dried at 70 °C for 14 h. Three independent biological replicates were prepared for each variety × treatment combination.

For extraction, approximately 2 g of flour per sample was extracted in 20 mL of 80% (v/v) aqueous methanol by overnight shaking at 70 rpm on a digital rotisserie tube rotator (Dlab Scientific, Beijing, China). Crude extracts were centrifuged at 2,739 × g in a benchtop fixed-angle centrifuge (Thermo Fisher Scientific, Johannesburg, South Africa), filtered through 0.22 μm nylon membrane filters into HPLC vials, and stored at 4 °C prior to analysis.

The cream × dehulled group was excluded following quality control assessment. This group separated distinctively from all other samples in Principal Component Analysis (PCA) and hierarchical clustering. It included approximately 1,200 unique features absent in all other groups (2,339 significant features relative to its control, compared to 539–1,425 in other contrasts). Because it displayed no systemic *m*/*z* or retention-time shifts, this anomaly was attributed to a sample handling artifact **(Figure S1a)**. Consequently, the final dataset comprised 24 samples across 8 experimental groups.

### 2.2 LC-MS/MS analysis

Samples were analyzed using a liquid chromatography-quadrupole time-of-flight (qTOF) tandem mass spectrometer (LCMS-9030 qTOF, Shimadzu Corporation, Kyoto, Japan) as described previously (Mendoza Cantu et al., 2026). Briefly, chromatographic separation was performed on a Shim-pack Scepter C18-120 column (100 mm × 2.1 mm, 1.9 μm; Shimadzu Corporation) maintained at 55 °C, with an injection volume of 3 μL. Mobile phase A consisted of 0.1% (v/v) formic acid in Milli-Q water (Merck, Darmstadt, Germany), and mobile phase B was UHPLC-grade methanol (Romil SpS, Cambridge, UK) containing 0.1% (v/v) formic acid. A concave gradient was applied at a flow rate of 0.4 mL min⁻¹ over a total run time of 15 min: initial 10% B held for 2 min, linear increase to 60% B over 3 min, to 90% B over 3 min, hold at 90% B for 3 min, return to 60% B over 1 min and to 10% B over 1 min, followed by 2 min of column re-equilibration.

Mass spectra were acquired in positive electrospray ionization (ESI+) mode under the following conditions: interface voltage, 4.0 kV; interface temperature, 300 °C; nebulization and drying gas flow, 3 L min⁻¹; heat block temperature, 400 °C; desolvation line temperature, 280 °C; detector voltage, 1.8 kV; and flight tube temperature, 42 °C. Sodium iodide was used for internal mass calibration. Full-scan MS1 and MS2 spectra were acquired simultaneously via data-dependent acquisition for precursor ions ranging from *m*/*z* 100 to 1,000 exceeding an intensity threshold of 2,000 counts. Precursor fragmentation was performed using argon collision gas at a collision energy of 30 eV with a 5 eV spread. A single pooled quality control (QC) sample was injected at the end of the acquisition sequence; as a single run, it served for general reference rather than dynamic instrument drift correction **(Figure S1b)**.

### 2.3 Feature detection and alignment

Raw MS/MS files were imported into MZmine (version 4.10.90) (Schmid et al., 2023) and processed as one batch. Mass tolerances were set based on measured instrument error (99th percentile ∼7 ppm). Feature detection was performed separately on MS1 and MS2 scans using automated noise thresholds, setting minimum intensity cutoffs at 1,000 and 100 counts, respectively. Chromatogram building was restricted to a retention time window of 0.5 to 12.6 min. Extracted ion chromatograms were built requiring a minimum of eight consecutive scans above 1,000 counts, an absolute peak height of 5,000, and a scan-to-scan *m*/*z* tolerance of 0.005 Da or 10 ppm. Chromatograms were smoothed using a Savitzky-Golay filter over a five scan window. Peaks were resolved via the local minimum resolver with a chromatographic threshold of 0.85, search range of 0.05 min, minimum peak height of 5,000, peak-to-edge ratio of 1.8, peak duration up to 1.51 min, and at least eight data points. MS2 scans were assigned to features within peak boundaries using a precursor tolerance of 0.01 Da or 10 ppm. Isotopologues were grouped within 0.002 Da or 10 ppm and 0.04 min RT (maximum charge state 2), retaining all features with MS2 spectra.

Features across all 24 samples were aligned using the Join Aligner algorithm with mass and retention time tolerances of 0.005 Da (or 10 ppm) and 0.1 min, respectively, weighting *m*/*z* three times higher than retention time. Missing values were recovered via gap filling within identical *m*/*z* and retention time windows using an intensity tolerance of 0.2 and a minimum of two data points. Redundant features were removed with a duplicate feature filter (0.0005 Da or 5 ppm, 0.08 min). Co-eluting features were grouped by shape correlation (metaCorrelate, window 0.056 min) requiring a Pearson shape correlation r ≥ 0.85 (≥5 data points) and height correlation r ≥ 0.7 across samples (excluding gap-filled values). Feature-level ion identity networking (Schmid et al., 2021) was performed with a tolerance of 0.002 Da or 5 ppm, evaluating [M+H]+, [M−H2O+H]+, [M+NH4]+, [M+Na]+, [M+K]+, [M−H+2Na]+, [M+2H]2+, and their corresponding dimeric [2M] forms. Pre-processing yielded 3,894 aligned features across the dataset.

### 2.4 Annotation and chemical class assignment

Structural annotation was performed using SIRIUS (version 6.3.7) (Dührkop et al., 2019) on MS2 spectra exported from MZmine (0.002 Da or 5 ppm tolerance). Molecular formula prediction combined *de novo* fragmentation tree computation for features below *m*/*z* 400 and bottom-up search for features at or above *m*/*z* 400, with a fragment mass accuracy of 10 ppm. Candidate structures were retrieved from biological databases integrated within SIRIUS (COCONUT, LOTUS, SuperNatural, KNApSAcK, ChEBI, FooDB, LIPID MAPS, MetaCyc, PlantCyc, and KEGG) (Afendi et al., 2012; Caspi et al., 2007; Chandrasekhar et al., 2025; Conroy et al., 2024; Degtyarenko et al., 2007; *FooDB*, 2026; Gallo et al., 2023; Hawkins et al., 2025; Kanehisa, 2000; Rutz et al., 2022). For features lacking confident biological matches, searches were expanded to PubChem via SIRIUS expansive search (applied to 376 of the 2,040 top-ranked structures, with 28 reaching a confidence of 0.64 or above). Up to four CSI:FingerID structural candidates were saved per feature, accepting structures with COSMIC confidence scores of ≥ 0.64 (Hoffmann et al., 2022). Chemical classes were assigned with CANOPUS (Dührkop et al., 2021) mapped to the NPClassifier pathway, superclass, and class at a probability of ≥ 0.7 (Kim et al., 2021). In parallel, MS2 spectra were queried against GNPS2 spectral libraries within feature-based molecular networking. Annotations were integrated hierarchically, with the priority GNPS library match > SIRIUS structure > CANOPUS class, yielding structural or class assignments for 2,022 of the 3,123 evaluated features.

Annotations were assigned confidence levels based on Metabolomics Standards Initiative (MSI) criteria (Sumner et al., 2007). GNPS library matches and SIRIUS structures with confidence ≥ 0.64 were designated as MSI Level 2 (putative compound identification; 412 features). *In silico* structures below this cutoff and class-only predictions were designated as MSI Level 3. MS2 spectra of all compounds discussed in the text were verified: library matches were compared against their reference spectra, and for glycosides, diagnostic aglycone fragments and sugar neutral losses were checked against the proposed structure. Annotations, MSI levels, and supporting evidence are provided in Table S2.

To annotate unknown derivatives of the O-methylsterigmatocystin pathway, candidate structures were generated using BioTransformer (version 3.0) (Wishart et al., 2022) starting from O-methylsterigmatocystin and sterigmatocystin structures. Predictions incorporated environmental microbial (EAWAG) transformations over two steps and CYP450 metabolism (mode 3). Generated products were neutralized, invalid valence structures were removed, and duplicates were merged based on InChIKey. The resulting 61 predicted structures, supplemented by PubChem reference compounds, formed a custom structural database for a second SIRIUS analysis with fixed [M+H]+ adducts and identical confidence thresholds.

Flavonoid conjugates were classified by substructure-matching of high-confidence structural candidates against core aglycone scaffolds in RDKit (v2026.03.5) (Greg Landrum et al., 2026) without stereochemical constraints. The largest matching core was retained; candidate structures with heavy-atom counts matching the core were classified as free aglycones, whereas larger structures were categorized as glycoside, acyl, prenyl, or oligomeric conjugates (Figure S5). Prenylated flavonoids were specifically defined by the presence of a characteristic MS2 fragment at [M+H − C4H8]+ (*m*/*z* 56.0626 ± 0.01 Da) with an intensity ≥5% of the base peak.

### 2.5 Feature-based molecular networking

Feature-based molecular networking (Nothias et al., 2020) was performed on GNPS2 using the aligned feature list and MS2 spectra exported from MZmine. Library matching and network edge construction required a cosine similarity of ≥0.7 with at least five matched fragment ions, resulting in 2,426 edges between 1,360 nodes. Only MS2 similarity edges were displayed. Molecular families comprising three or more nodes (116 families, 1,085 features) were included in downstream analysis and named according to their predominant class or Level 2 annotations. A family of nylon-6 cyclic oligomers (113.084 Da repeat) was identified as a contaminant and excluded. In-source fragments were merged into their parent nodes for network visualization.

To evaluate whether features exhibiting similar response patterns to processing clustered non-randomly within the network, response labels were permuted 5,000 times across networked nodes while keeping the network fixed. The observed number of edges connecting nodes within the same response group was compared against the permuted distribution using a one-sided permutation test (Figure S4). Edges likely connecting redundant precursor/product ions of a single compound (e.g., same correlation group, adducts, isotopologues, or |ΔRT| < 0.05 min) were excluded from this analysis.

### 2.6 Data processing and statistical analysis

Feature tables were analyzed in Python (version 3.12.2) using pandas (version 3.0.5) (McKinney, 2010), NumPy (version 2.5.2) (Harris et al., 2020), SciPy (version 1.16.3) (Virtanen et al., 2020), and scikit-learn (version 1.9.0) (Pedregosa et al., 2011). A prevalence filter requiring feature detection in at least two replicates of at least one group retained 3,123 of the 3,894 initial features. Missing values were imputed by drawing random values between 0.1 and 0.5 times the minimum positive peak area in the dataset (fixed seed). Peak areas were normalized to sample dry weights and log₂-transformed prior to analysis.

Differential feature abundance was evaluated using Welch’s t-test for each processing treatment against its corresponding varietal control (five contrasts), alongside pairwise comparisons among control varieties (three contrasts). Malted and dehulled samples were also directly compared in red and brown varieties (two contrasts) to assess the effect of testa removal. Fold changes (log_2_FC) were calculated as differences between mean log₂ intensities, with p-values corrected using the Benjamini-Hochberg false discovery rate procedure per contrast. Features were considered significant at q < 0.05 and |log₂FC| > 1. Principal component analysis (PCA) was performed on all 3,123 features after mean centering and unit-variance scaling. Hierarchical cluster analysis was performed on the 2,105 features significant in at least one contrast using z-score normalization and Ward’s linkage on Euclidean distances. Clustering quality against experimental groups was quantified using the Adjusted Rand Index (Hubert & Arabie, 1985). Variety-specific responses were evaluated via two-sided Fisher’s exact tests comparing the proportion of features altered exclusively in one variety versus those shared across varieties relative to baseline control differences.

To avoid overcounting individual compounds in class-level summaries, redundant features were consolidated into single representatives per MZmine correlation group and ion identity network. Correlation edges were classified based on diagnostic *m*/*z* differences corresponding to isotopologues, adducts ([M+Na]+, [M+K]+, [M+NH_4_]+), or neutral losses (e.g., hexose, deoxyhexose, pentose, glucuronide, rutinose, H_2_O). Neutral losses were flagged as confident in-source fragments (123 features) if the fragment ion appeared in the parent MS2 spectrum, apex retention times matched within 0.02 min, retention time exceeded 1.0 min, and feature intensities correlated strongly across samples (r ≥ 0.7 or a coefficient of variation (CV) of the fragment-to-parent intensity ratio ≤ 0.15). The [M+H]+ ion was prioritized as the compound representative, followed by non-fragmented members with confident annotations, MS2 coverage, or highest signal intensity. Uncorrelated group members (r < 0.7) and early-eluting neutral losses (<1.0 min, representing real oligosaccharides, such as those in the raffinose-family) were retained as distinct compound representatives. This reduction yielded 1,920 primary compound representatives across 3,123 total features. All features were used for univariate statistics, PCA, hierarchical clustering, and pathway enrichment; primary representatives were used for class-level summaries (Figure 2, Figure S3) and comparative plots (Figure 3, excluding in-source fragments).

**Figure 1.**
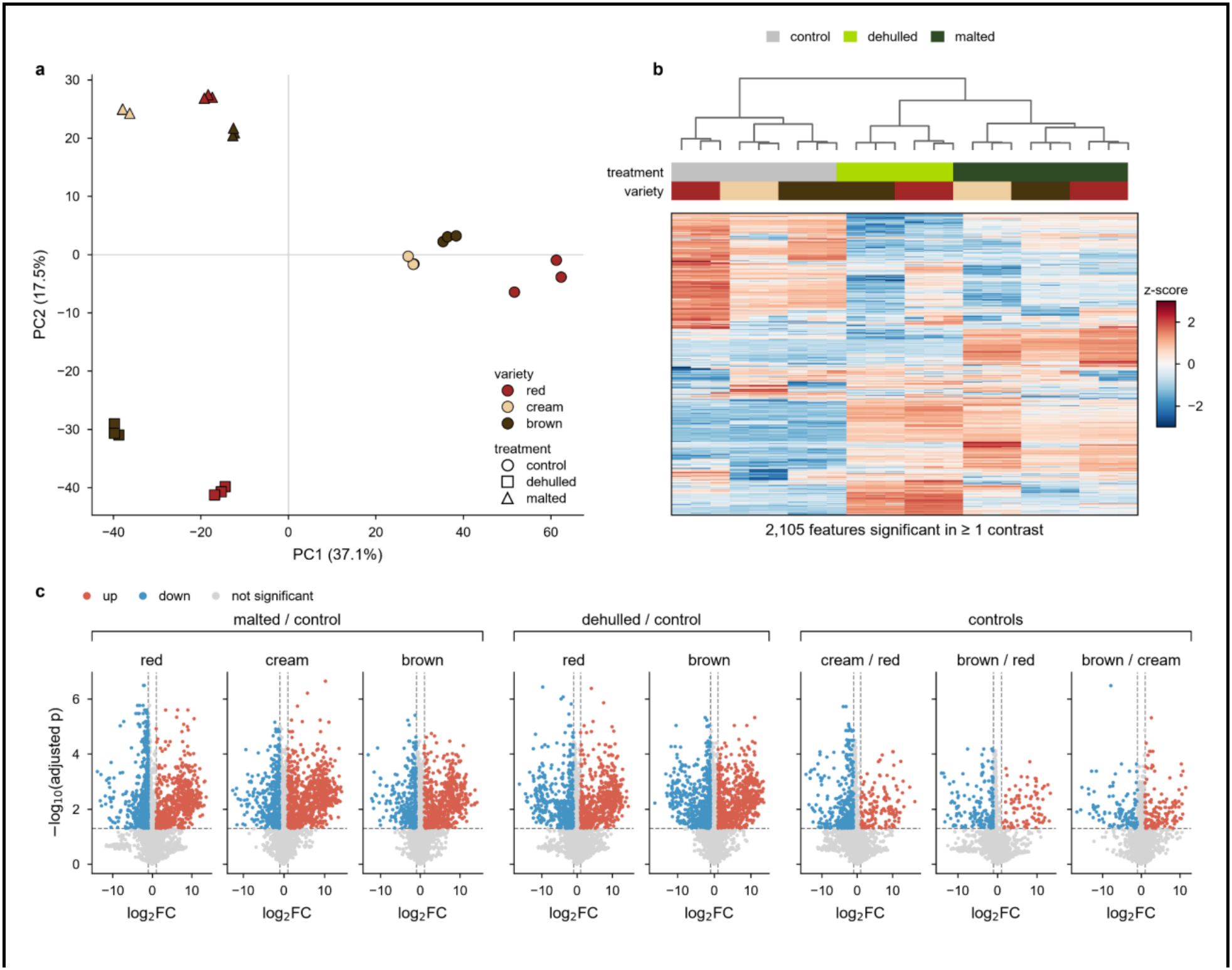
Treatment-induced variance separates Bambara groundnut samples prior to varietal differences. The dataset comprises 3,123 features across 24 samples (3 varieties × control, dehulled, and malted conditions; n = 3; cream dehulled samples excluded). **(a)** PCA score plot of mean-centred and scaled feature data. **(b)** Hierarchical clustering of the 2,105 features demonstrating significant differential abundance in ≥ 1 of the 8 pairwise contrasts. Significance was established at q < 0.05 and |log₂FC| > 1. Feature intensities are z-scored; both samples and features were clustered using Ward’s linkage on Euclidean distances. Variety color coding corresponds to panel (a). **(c)** Volcano plots of the 8 pairwise Welch contrasts: five compare malted or dehulled samples with the control of the same variety, and three compare the controls of the different varieties against one another. The x-axis represents the log₂FC of the first-named group relative to the second. Dashed lines denote the statistical significance thresholds (q = 0.05 and |log₂FC| = 1). Features significantly enriched or decreased in the first-named group are highlighted in red and blue, respectively, while non-significant features are shown in grey.

**Figure 2.**
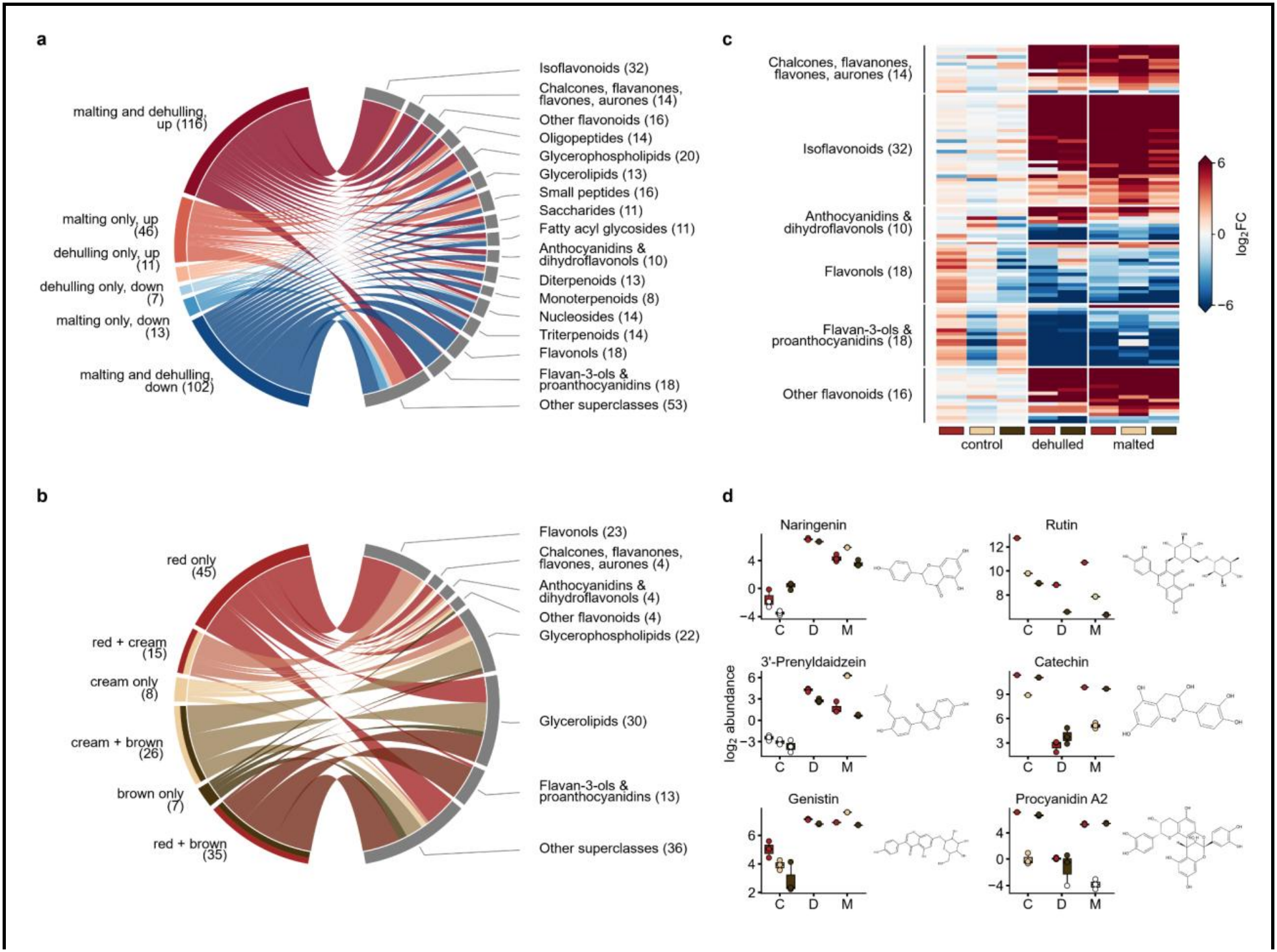
Processing shifts flavonoid metabolism toward isoflavonoids and removes testa tannins. **(a)** The 295 class-annotated features changed by processing (one representative per compound, with an NPClassifier superclass), linked by response (left) to superclass (right; flavonoids by class; superclasses with < 8 features pooled). A feature is included if, compared with the control of the same variety, it changed significantly (q < 0.05, |log₂FC| > 1) and in the same direction in ≥ 2 of 3 varieties after malting, or in both red and brown after dehulling. “Malting and dehulling” means the other treatment also significantly changed the feature in the same direction, in at least one variety. Otherwise, it is “malting only” or “dehulling only”. **(b)** The 136 annotated features in which one control variety is significantly higher or lower than both others (q < 0.05, |log₂FC| > 1), linked from the variety or pair of varieties where they are more abundant. When all three varieties differ (22 features), the middle one is grouped with the variety it is closer to. **(c)** Changed flavonoid and isoflavonoid features of (a), by branch. Control columns are centered on the mean control; treated columns show log₂FC vs the same variety’s control, clipped at ±6. **(d)** Six compounds across groups (C, control; D, dehulled; M, malted; colored by variety (red, cream; brown) n = 3); open points were not detected and are imputed (set at 0.1–0.5× the smallest peak area observed in the dataset). Each compound is counted once: adducts, isotopes, in-source losses, and features correlated with a representative (r ≥ 0.7) are merged. Classes are NPClassifier predictions; names are library annotations (MSI level 2; Table S2).

**Figure 3.**
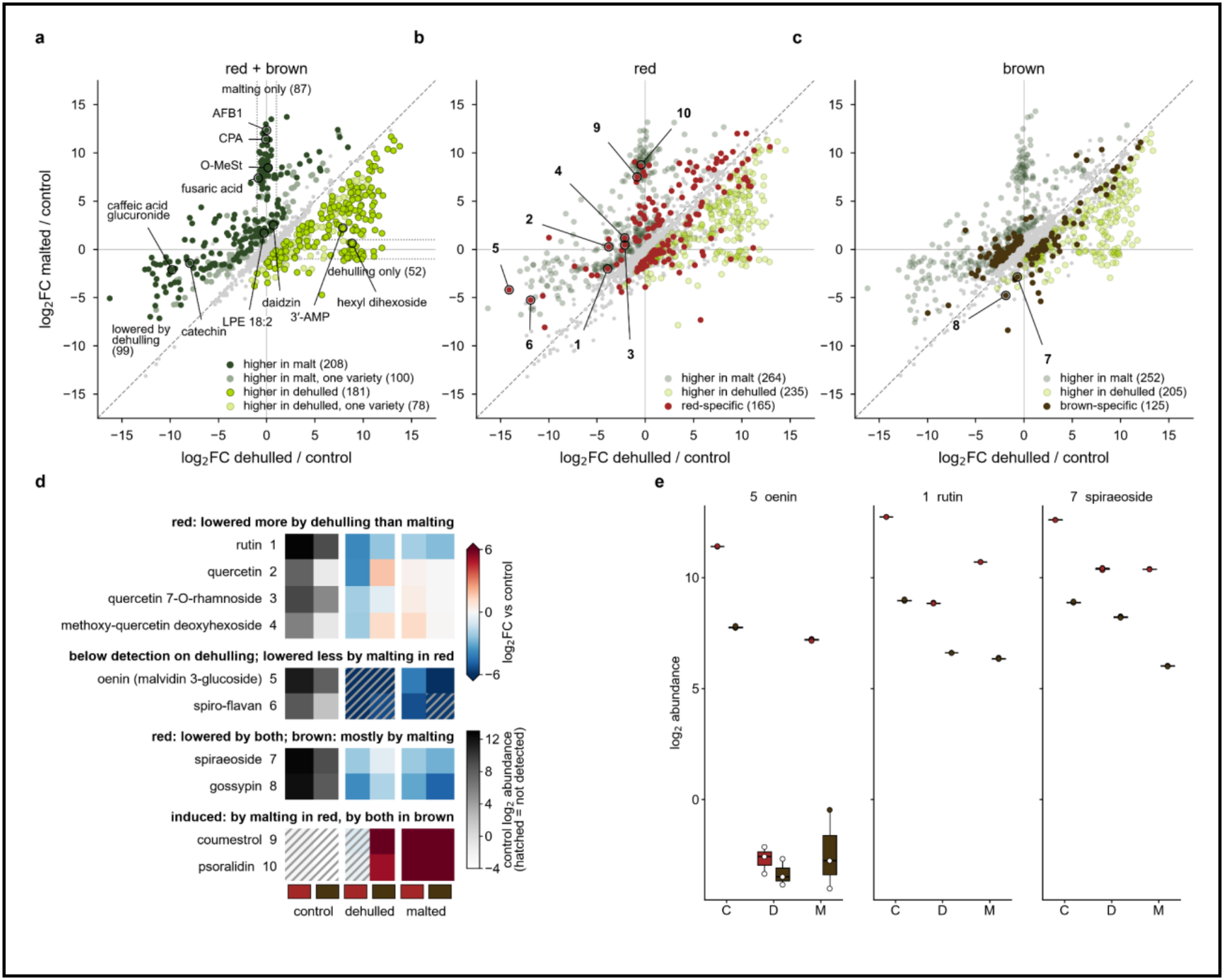
Dehulling and malting compared feature by feature. **(a–c)** log₂FC vs control after dehulling (x) and malting (y); dashed line, equal response. Group representatives only, with confident in-source fragments removed. **(a)** Red and brown together: mean log₂FC of the two varieties, for features that change in the same direction in both. Higher in malt or dehulled: malted vs dehulled contrast significantly (q < 0.05, |log₂FC| > 1) in both varieties, or in one with |log₂FC| > 1 in the other (“one variety”). Dotted lines mark bands where the other treatment changed a feature less than twofold. Rings mark compounds named in the text (AFB1, aflatoxin B1; CPA, α-cyclopiazonic acid; O-MeSt, O-methylsterigmatocystin; LPE, lysophosphatidylethanolamine; 3’-AMP, adenosine 3’-monophosphate). **(b,c)** Each variety alone. Variety-specific: significant in that variety, while the other variety does not exceed |log₂FC| > 1 in the same direction. Numbered rings mark the compounds in d. **(d)** Flavonoids and coumestans behind the variety-specific points; control columns show mean log₂ abundance, treated columns log₂FC vs control; hatched cells, not detected in any replicate. **(e)** Three compounds from (d) (C, control; D, dehulled; M, malted; n = 3), colored by variety (red, cream, brown). Log₂ abundance is the log₂ of peak area divided by sample weight; open points were not detected and are imputed. Names are GNPS library or SIRIUS annotations (MSI level 2; Table S2).

For class-level evaluations, a feature was defined as responsive to malting if significantly altered in the same direction across at least two varieties, and responsive to dehulling if significantly altered in the same direction in both red and brown varieties. Categorizations such as “malting-only” or “dehulling-only” reflect significant changes under one treatment and absence of significant change under the other (at q < 0.05 and |log_2_FC| > 1), without ruling out sub-threshold trends. Features exhibiting discordant directions were excluded from class summaries. In Figure 3, features were assigned to response categories if significant in one variety with a concordant trend (|log_2_FC| > 1) in the other.

### 2.7 Fungal source of the malting signal

Annotations across all pipelines were screened against a curated list of fungal metabolites and mycotoxins, matching precursor *m*/*z* values against [M+H]+, [M+Na]+, [M+NH4]+, and [M+H−H_2_O]+ adducts within 10 ppm. Candidate matches for key mycotoxins (aflatoxin B1, O-methylsterigmatocystin, α-cyclopiazonic acid, and fusaric acid) were manually validated against raw extracted ion chromatograms.

Metabolic pathway enrichment was conducted using mummichog (version 2.7.0) (Li et al., 2013) in ESI+ mode with a 10 ppm mass tolerance and 1,000 permutations per variety. The full dataset of 3,123 features served as the reference background, while features significantly elevated in malted samples relative to controls (q < 0.01, log₂FC > 1; representing 12–18% of features) formed the target sets. Organism-specific metabolic models were constructed from KEGG (Kanehisa, 2000) for *Aspergillus flavus* NRRL 3357, *Fusarium oxysporum*, *Fusarium verticillioides*, and cowpea (*Vigna unguiculata*, plant baseline), restricting network pathways to genome-encoded reactions. Fungal origins were inferred only for pathways significantly enriched in fungal networks but absent from the plant model.

Malting-specific features were defined as those significantly enriched in malted over control seeds (q < 0.05, log₂FC > 1) across all three varieties while showing no significant increase following dehulling in red or brown varieties. Of 445 features uniformly increased by malting, 143 were non-significant in dehulled contrasts, and 93 unique compounds were retained. Among these, 80 had MS2 spectra, and the 59 with at least five fragment peaks were searched against public spectral data using fastMASST (Mongia et al., 2024) (precursor tolerance 0.05 Da, fragment tolerance 0.02 Da, cosine ≥ 0.7). Spectral matches were filtered at precursor error ≤ 0.02 Da with ≥5 matched fragment peaks. Source organisms were mapped via microbeMASST (Zuffa et al., 2024) and plantMASST (Gomes et al., 2024). Features were designated as fungus-specific if they matched ≥3 fungal files, fungal matches accounted for ≥80% of total microbial matches, and plant matches did not exceed 2 files; only files with a microbeMASST or plantMASST taxon were counted. To place each match in context, all matched files were linked to their sample metadata through pan-ReDU (El Abiead et al., 2025), Global FoodOmics (Gauglitz et al., 2022) (MSV000084900), and the MassIVE and Metabolomics Workbench dataset records (Sud et al., 2016), and studies deposited under several identifiers were merged.

## 3. Results and discussion

### 3.1 Processing, not variety, drives Bambara groundnut metabolome variation

Processing method, rather than varietal differences, was the predominant driver of chemical variation in Bambara groundnut. After feature detection and prevalence filtering, the final dataset comprised 3,123 molecular features. The PCA (**Figure 1a**) clearly differentiated samples according to processing method across all varieties, while samples within individual color classes clustered tightly together within the treatment groupings. The first principal component (PC1, 37.1% variance explained) separated control seeds from both processing treatments, whereas PC2 (17.5% variance explained) differentiated dehulled from malted samples. Hierarchical clustering analysis of the 2,105 significant features (**Figure 1b**) revealed the same pattern: samples clustered primarily according to processing method and secondarily according to color class, and the processed clusters were closer to each other than to the controls. Cutting the dendrogram at eight clusters recovered the eight variety × treatment groups. Because both dehulling and malting share an initial 20 h soaking step and subsequent 70 °C drying, PC1 likely captures metabolic shifts induced by hydration and thermal processing, whereas PC2 reflects the physiological differences between germination during malting and physical testa removal during dehulling.

Heatmap analysis (**Figure 1b**) revealed distinct feature clusters modulated by processing: certain metabolites responded universally to both processing methods, whereas others were altered exclusively by dehulling or by malting. The volcano plots (**Figure 1c**) illustrate the extent of these changes: while the control varieties differed from one another in 251 to 473 features, dehulling altered 1,028 to 1,193 features per variety and malting 903 to 1,262. However, only a subset of these changes were shared across varieties. Red and brown, the two varieties evaluated across all conditions, shared approximately half of their significantly altered features in the same direction: 700 of 1,405 features during malting (49.8%) and 796 of 1,411 features during dehulling (56.4%) (**Table S1**).

The link between variety-specific features (those changed in only one variety) and baseline differences between varieties depended on the processing method. For malting, variety-specific features were no more likely than shared features to differ between red and brown controls (83 of 698, 12%, vs 84 of 700, 12%; Fisher’s exact test, p = 1). In contrast, for dehulling, variety-specific features were twice as likely as shared features to differ between controls (119 of 601, 20%, vs 74 of 796, 9%; p < 0.001; **Figure S2**).This outcome aligns with the physical mechanics of dehulling, which selectively strips the seed coat (testa), which is the primarily locus for pigments such as anthocyanins and condensed tannins that define varietal coloration (Lepiniec et al., 2006; Okafor et al., 2022).

### 3.2 Dehulling and malting reshape the metabolome of Bambara groundnut

CANOPUS-based chemical classification revealed consistent metabolic alterations following dehulling and malting: isoflavonoids and early flavonoid intermediates (chalcones and flavanones) were elevated, whereas downstream flavonols and flavan-3-ols were decreased (**Figure 2a,c**). However, varieties exhibited distinct baseline profiles: 136 annotated features were significantly higher or lower in one variety than in the other two, with the largest subset enriched in red controls (45 features; **Figure 2b**). About a third of these baseline markers were flavonoids, with red controls accounting for 14 of the 23 flavonols that differed across varieties. Conversely, flavan-3-ols distinguished the pale cream variety from its colored counterparts: in 12 of 13 differing flavan-3-ols, red and brown controls exhibited 2.2 to 11.1 log_2_-fold higher levels than cream controls.

Both dehulling and malting have an initial 20-hour soaking phase. Soaking rehydrates the seed and reactivates endogenous metabolic pathways, including proteases and lipases, while simultaneously leaching hydrophilic compounds into the soak water (Adetokunboh et al., 2022; Ojo, 2022; Yu et al., 2015). The shared processing steps, particularly soaking, may partly account for the concordant metabolic responses observed in 73.9% (218 of 295) of the annotated features altered by processing(**Figure 2a**). Beyond soaking, the two processes diverge fundamentally. Malting has a 120-hour controlled germination phase that drives extensive biotransformations (Adetokunboh et al., 2022). Dehulling involves physical removal of the testa, selectively reducing testa-localized compounds while increasing the relative concentration of the metabolites in the cotyledons. This difference is reflected in the number of features affected: malting alone changed about three times more features than dehulling alone (59 vs 18 features).

Soaking is known to initiate the early stages of germination, during which seeds produce defense compounds such as isoflavones, prenylated isoflavonoids, and pterocarpans (Simons, Vincken, Bohin, et al., 2011; Simons, Vincken, Roidos, et al., 2011). Accordingly, isoflavonoids, mainly isoflavones, pterocarpans, and isoflavanones, increased in both treatments, along with their precursors, chalcones and flavanones (**Figure 2c; Figure S3**). Among the putatively annotated compounds, the isoflavone glucoside genistin and the prenylated isoflavone 3’-prenyldaidzein, which were not detected in the controls, increased with both treatments, as did the flavanone naringenin (**Figure 2d**). Most isoflavonoids were not detected in the controls and rose by a median of 7 to 9 log₂ fold. Flavonols, in contrast, decreased with both treatments (16 of 18 features). These compounds are part of the seed’s initial chemical pool: they accumulate during seed development, mainly as glycosides, and many of them are located in the testa (Lepiniec et al., 2006; Okafor et al., 2022). The concomitant increase in flavanone precursors and isoflavonoids, alongside a decrease in flavonols, suggests differential responses among flavonoid biosynthetic branches, potentially associated with the early stages of germination initiated during soaking.

Dehulling removes the testa, the seed tissue with the highest concentration of tannins (Mashau et al., 2025), and thus flavan-3-ols and proanthocyanidins decreased more than for the malted samples (median log₂FC −8.6 vs −5.8). Seven of the 17 features that decreased after dehulling were no longer detected in either dehulled variety, compared with four of 17 after malting. Four of them, including epigallocatechin and a procyanidin, were undetectable after dehulling but remained detected in all red and brown malted samples (**Figure S3**). Catechin and procyanidin A2 illustrate the same pattern in red and brown seeds. Both compounds decreased sharply after dehulling but changed little after malting (**Figure 2d).** Both were also more abundant in red and brown than in cream controls, consistent with their location in the testa, and procyanidin was barely detected in cream (**Figure 2b)**.

Malted Bambara groundnut went through a more complex biochemical transformation than dehulled Bambara groundnut: malting alone increased 46 features, compared to 11 for dehulling alone (**Figure 2a**). The classes with the most malting-only increases were peptides (11 features), glycerophospholipids (8 features), and isoflavonoids and flavonoids (6 features; **Figure 2a)**. Beyond the shared metabolic responses, malting was associated with additional increase in a few flavonoids. Among the six flavonoids and isoflavonoids, the isoflavone glycosides malonyldaidzin and a daidzein hexoside increased, compounds known to accumulate during legume germination (Quinhone & Ida, 2015). Eight of the 10 di- and tripeptides increased with malting, and four were detected only after malting (**Figure S3**), which indicates proteolysis during germination (Bera et al., 2023). Two of the three cyclic peptides were also detected only after malting; they may come from germination itself, from cyclization of dipeptides during drying, or from microbial growth (Borthwick & Da Costa, 2017; Otsuka et al., 2019). Proteolysis and formation of these peptides are known to shape the flavor of malted products. For example, γ-glutamyl dipeptides such as γ-Glu-Val and γ-Glu-Leu, which increased in all malted samples, have been reported as kokumi (flavor-enhancing) compounds (Dunkel et al., 2007). Glycerophospholipids, mostly glycerophosphoethanolamines, predominantly increased (15 of 20 features): seven with both treatments and eight with malting only (**Figure S3**). This is consistent with membrane remodeling that starts during the soak and continues through germination (Doria et al., 2019), although microbial growth may also contribute. Among the malting-only increases, two features classified as chromanes, which are pooled into “other superclasses” in Figure 2a, were putatively annotated as the fungal metabolites aflatoxin B1 and O-methylsterigmatocystin.

### 3.3 The diverging metabolome of Bambara groundnut under dehulling and malting

To directly compare the two processes, feature fold changes following dehulling were plotted against fold changes following malting relative to controls (**Figure 3a**). Although most features responded concordantly and clustered along the diagonal, two distinct sub-populations exhibited treatment-specific trajectories in red and brown varieties: 208 features were preferentially enriched by malting, whereas 181 features were preferentially enriched by dehulling.

Dehulling resulted in depletion of 99 features that were largely retained during malting (median log₂FC -5.9 vs -0.9; lower left, **Figure 3a**), directly reflecting testa removal in dehulled seeds versus seed coat retention in malted seeds. Annotated features in this group included catechin, epigallocatechin, and a procyanidin B2, although most proanthocyanidins were lost after both treatments, and a caffeic acid glucuronide. Nucleoside-class features were similarly depleted by dehulling but maintained during malting, likely because active nucleotide synthesis and salvage pathways during germination replenished pools leached during soaking (Stasolla et al., 2003). Conversely, 3’-AMP (an RNA degradation product) increased after dehulling (log₂FC +7.9 vs. +2.2). Beyond eliminating testa constituents, dehulling resulted in a unique cluster of 52 features that remained unchanged during malting (horizontal band, **Figure 3a**), 13 of which were detected exclusively in dehulled seeds. Among these was a putatively annotated hexyl dihexoside, a hexanol conjugate potentially associated with lipoxygenase-mediated oxidation of fatty acids released from damaged cellular membranes (Matsui & Engelberth, 2022). This indicates active lipid oxidation after testa removal, which wounds the cotyledons and exposes them to oxygen during dehulling (Mashau et al., 2026).

Conversely, malting produced a prominent vertical cluster in **Figure 3a**: 87 features that increased with malting but were essentially unresponsive to dehulling (<2-fold change). This cluster contained compounds previously discussed, namely peptides and isoflavone glycosides, which only increased during the malting step, as well as lyso-glycerophosphoethanolamines (LPE 18:1 and 18:2, each as two isomers, and putatively LPE 18:3), key markers of membrane phospholipid degradation during sprouting (Doria et al., 2019). Notably, this group also contained fungal secondary metabolites detected exclusively in malted seeds, putatively annotated as aflatoxin B1, O-methylsterigmatocystin, and α-cyclopiazonic acid, typical of *Aspergillus* species (Chang et al., 2009) and fusaric acid, characteristic of *Fusarium* species (Bacon et al., 1996). The emergence of these metabolites points towards fungal growth during germination, signaling potential mycotoxin presence as a food safety risk of malting under these conditions (Otto et al., 2020).

Varietal comparisons (**Figure 3b,c**) identified significant malted-versus-dehulled differences that were variety-specific (165 in red, and 125 in brown). The clearest varietal differences involved flavonols and anthocyanins (**Figure 3d**). Quercetin and its glycosides (rutin, quercetin 7-O-rhamnoside, and methoxy-quercetin deoxyhexoside) were significantly more abundant in red than in brown controls (log₂FC +3.8 to +9.0, q ≤ 0.042). In red seeds, dehulling lowered all four flavonols (log₂FC -2.1 to -3.9), whereas malting lowered only rutin (-2.0). In brown seeds, three of the four were near background levels in the controls, and only rutin decreased, after both dehulling and malting. Because quercetin glycosides are common in legume seed coats (Beninger & Hosfield, 2003; Ojwang et al., 2012), dehulling the red variety strips a major portion of these antioxidant polyphenols (Beninger & Hosfield, 2003; Okafor et al., 2022) relative to malting. Similarly, the seed coat pigment oenin (malvidin 3-glucoside), a pigment with reported antioxidant activity that also occurs in the seed coats of colored beans (Beninger & Hosfield, 2003), and a spiro-flavan were no longer detected after dehulling in either variety, again, consistent with their location in the pigmented testa. However, during malting, red seeds retained a substantial fraction of oenin, whereas it was barely detected in brown seeds (**Figure 3e**). Brown seeds also had lower amounts of spiraeoside and gossypin primarily after malting, whereas red seeds had lower amounts to a similar extent after both treatments.

The two varieties also exhibited divergent metabolic responses following processing, potentially reflecting differences in their responses to the initial soaking step. In red seeds, soaking elevated lipid species that remained unchanged in brown seeds. Conversely, during soaking, brown seeds produced coumestrol, a potent phytoestrogen characteristic of germinating legumes such as soybean and alfalfa (Boué et al., 2000; Ohta et al., 2021), and the related coumestan psoralidin, first described from the legume *Cullen corylifolium* (Sharifi-Rad et al., 2020), neither of which were detected in dehulled red seeds (**Figure 3d**). Red seeds produced these coumestans only during subsequent germination, ultimately reaching higher relative concentrations than brown seeds post-malting. Thus, varietal differences in coumestan accumulation reflect kinetic variations in production timing rather than underlying biosynthetic capacity.

### 3.4 The molecular network of Bambara groundnut reveals family-level responses to processing

The feature-based molecular network of Bambara groundnut (**Figure 4a**) illustrates the broad structural diversity of its chemical space: 1,085 features formed 116 molecular families (≥ 3 nodes). Lipids, terpenoids, and shikimate-derived compounds were the most represented NPClassifier pathways. Metabolic modifications due to processing were non-randomly distributed throughout the network: features altered specifically by malting clustered together roughly four times more frequently than expected by chance, whereas dehulling-responsive features showed no significant network clustering (**Figure S4a,b**). The main lipid families in the network were glycerolipids and glycerophospholipids, the latter as phosphatidylethanolamines (PEs), phosphatidylcholines (PCs), and their lyso forms. In legume seeds, glycerolipids serve mainly as energy reserves and glycerophospholipids as membrane components, which are remodeled as the seed germinates and grows (Doria et al., 2019; Yu et al., 2015). The shikimate-derived compounds include the isoflavonoid, flavonol, and flavan-3-ol families detailed above. The terpenoids formed two primary molecular families: the soyasaponins, oleanane-type triterpenoid glycosides characteristic of legumes (Yates et al., 2021), and kaurane-type diterpenoids.

**Figure 4.**
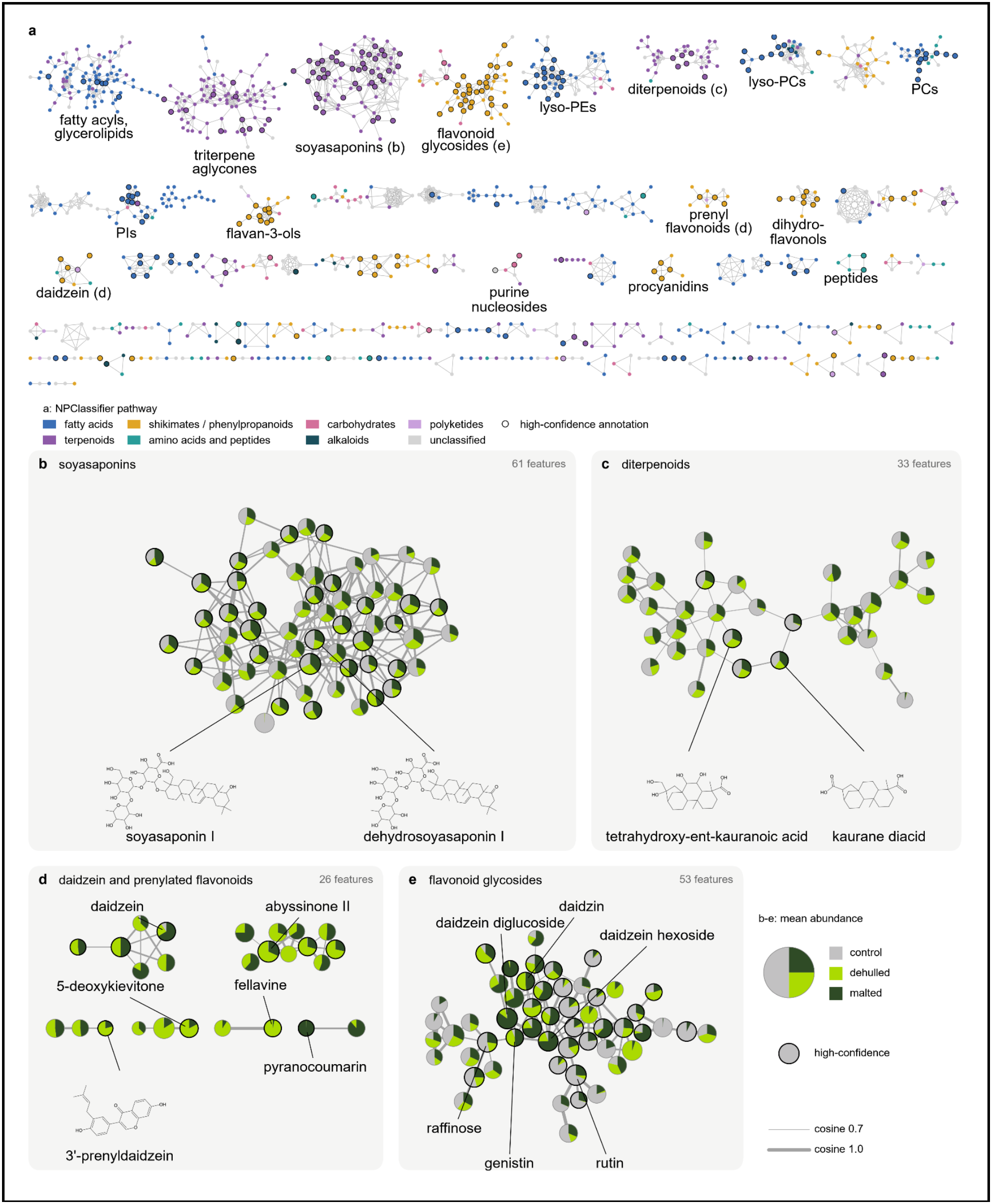
The molecular network of Bambara groundnut. **(a)** The 116 molecular families of ≥ 3 features (1,085 features; MS2 cosine ≥ 0.7), colored by NPClassifier pathway; outlined nodes are MSI level 2 annotations, and letters mark the families in (b–e). “Triterpene aglycones” are largely in-source fragments of soyasaponins; a nylon-6 contaminant family is not shown. **(b–e)** Selected families, one node per compound, drawn as pies of mean abundance in control, dehulled, and malted seeds, averaged across varieties; node area scales with log abundance and edge width with cosine score. **(b)** Soyasaponins. **(c)** Kaurane-type diterpenoids. **(d)** Daidzein and prenylated flavonoids. **(e)** Flavonoid glycosides, which cluster by sugar loss regardless of aglycone. Names are GNPS library or SIRIUS annotations (MSI level 2; Table S2).

The soyasaponin molecular family remained largely stable across both treatments, with a slight tendency to decrease: 14 of 56 compounds changed significantly, mostly declining (**Figure 4b**). This stability is consistent with reports that soyasaponin profiles undergo major remodeling primarily during later stages of germination (Krishnamurthy et al., 2014). Soyasaponin I, the dominant group B soyasaponin in legumes (Shiraiwa et al., 1991) and the most abundant member of the family, did not change significantly across treatments or varieties. Soyasaponin I is associated with hypocholesterolemic, anti-inflammatory, and anticancer activities, mainly in cell and animal studies (Antar et al., 2024; White & Dilger, 2024), while contributing bitterness and astringency to legume products (Heng et al., 2006). Conversely, dehydrosoyasaponin I, an oxidized form of soyasaponin I and a potent activator of large-conductance calcium-activated potassium channels originally isolated from the legume *Desmodium adscendens* (McManus et al., 1993), decreased significantly following both dehulling and malting.

None of the 31 networked kaurane features increased under either processing method (**Figure 4c**). For example, tetrahydroxy-ent-kauranoic acid remained stable, whereas a kaurane diacid (**Figure 4c**) decreased after dehulling, suggesting partial localization within the testa. Although ent-Kaurane diterpenoids share their biosynthetic origin with the gibberellin phytohormones and mediate plant defense in other taxa (Fu et al., 2016), classical bioactive gibberellins (GA1, GA3, GA4) were not detected under the present analytical conditions.

Flavonoids clustered within the molecular network according to conjugate class rather than aglycone identity, as MS2 fragmentation is dominated by characteristic sugar and prenyl neutral losses. Each conjugate class displayed distinct treatment responses (**Figure 4d,e**). Dehulling favored prenylated flavonoids: six of the nine putatively annotated prenyl flavonoids were absent in raw seeds, and six were more abundant after dehulling than after malting, including fellavine, 5-deoxykievitone, and 3’-prenyldaidzein (**Figure 4d**). Malting selectively enriched isoflavone glycosides: all nine increased following both processing methods, while daidzein diglucoside and two daidzein hexosides reached significantly higher relative abundances post-malting (**Figure 4e**). Malting also favored modified prenyl structures: corylin, which differs from 3’-prenyldaidzein by a cyclized prenyl group, was enriched in malted samples across varieties, consistent with oxidative cyclization of the prenyl group during germination (Simons, Vincken, Roidos, et al., 2011). Furthermore, psoralidin, a prenylated coumestan with antimicrobial activity (Sharifi-Rad et al., 2020), was more abundant in malted red seeds. Across the 70 confidently annotated flavonoids, the type of conjugate thus appeared to be important determinants of processing-associated metabolic responses (**Figure S5a,b**): proanthocyanidin oligomers were severely depleted (median log₂FC -8.3 post-dehulling, -6.1 post-malting), total glycosides as a whole barely changed, and prenylated flavonoids increased the most in relative abundance (+7.8 and +7.3 log₂FC).

### 3.5 Malting introduces an Aspergillus metabolite signature

Malting uniquely introduced a set of features across all three varieties indicative of fungal growth, primarily by *Aspergillus* species. Pathway enrichment analysis of the malting-induced features against KEGG metabolic models for *Aspergillus flavus* and cowpea (plant baseline; *Vigna unguiculata*) identified pathways present only in the fungal model: aflatoxin biosynthesis across all three varieties (**Figure 5a**). Enriched pathways shared between plant and fungal models comprised primary metabolism (e.g., taurine and hypotaurine metabolism, pantothenate/CoA biosynthesis, and branched-chain amino acid degradation), common to both kingdoms. Conversely, pathways found only in the cowpea model included flavonoid and isoflavonoid biosynthesis, reflecting endogenous seed responses described above. *Fusarium* models were also tested because fusaric acid was detected (highest in malted cream), but no *Fusarium*-specific pathways were identified. This is explained in part by an absence of a KEGG pathway for Fusaric acid, so no additional evidence for the presence of *Fusarium* was obtained.

**Figure 5.**
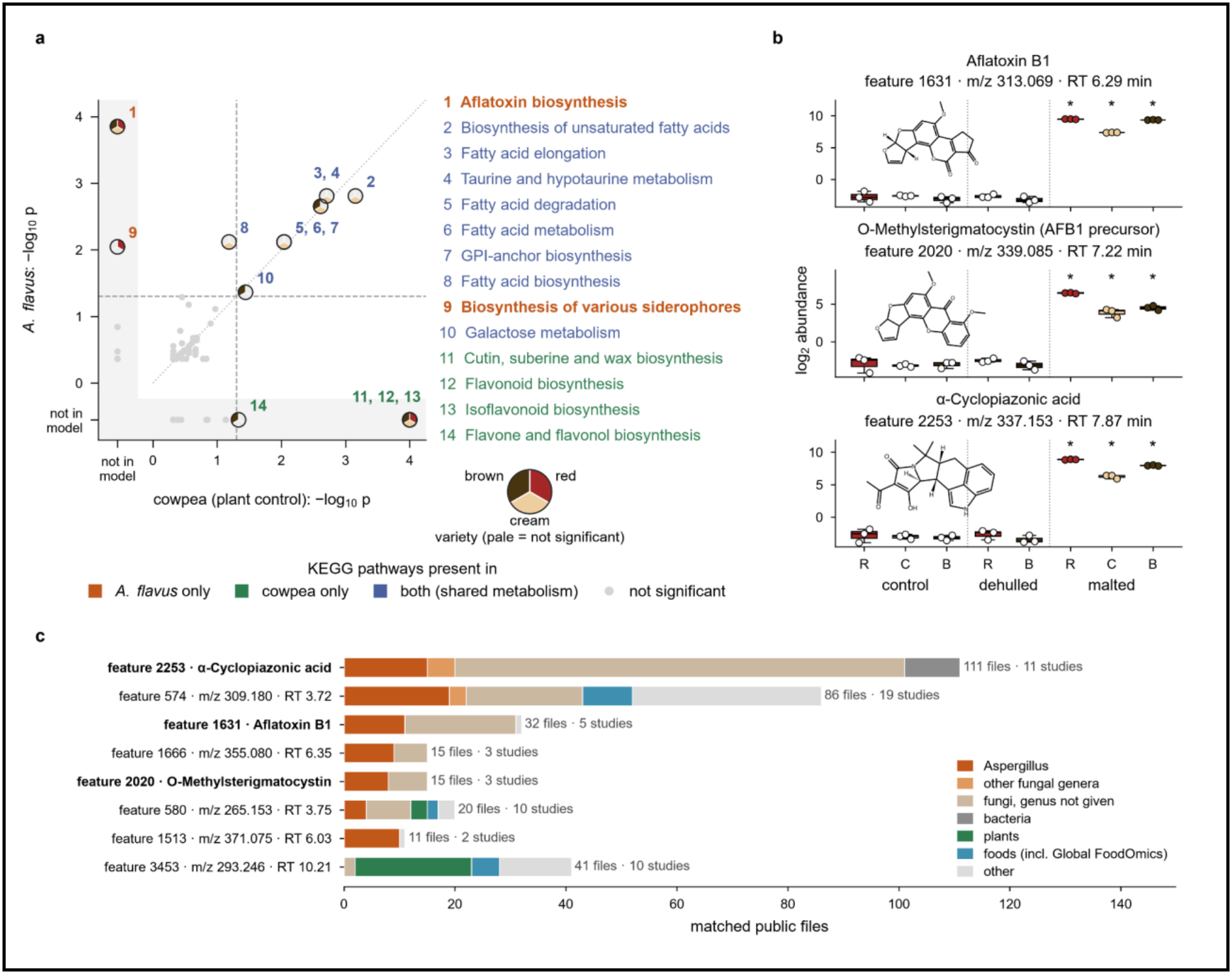
A fungal metabolite signature in malted Bambara groundnut. **(a)** Mummichog pathway enrichment against KEGG models of *A. flavus* and cowpea (plant control), using all 3,123 features as input and those more abundant under malted conditions (q < 0.01, log₂FC > 1 vs the same variety’s control) as the significant list. Each axis shows the lowest p-value of the three varieties; pathways absent from a model sit in its “not in model” strip; dashed lines mark p = 0.05 (mummichog gamma permutation-adjusted p-values, not corrected across pathways); pie wedges show the varieties with p < 0.05. Aflatoxin biosynthesis reaches p = 0.0001, 0.0008, and 0.0038 in red, cream, and brown, and siderophore biosynthesis has a p=0.009, however upon inspection the predicted structures are not supported by the MS2 data; matches are by mass alone. **(b)** The three annotated *A. flavus* metabolites across the eight groups (R, C, B: red, cream, brown; n = 3). Colored points are measured; open points were not detected and are imputed. * q < 0.05 and |log₂FC| > 1 vs the same variety’s control. **(c)** Public files matching the eight fungus-specific malting features, colored by taxon. The numbers of matched files and datasters are shown per feature. Unannotated features are represented by *m*/*z* and retention time, and the O-methylsterigmatocystin series members as putative (MSI level 3). No *Fusarium* file matched these features. Names are GNPS library or SIRIUS annotations (MSI level 2; Table S2).

Because the previous mummichog analyses evaluate pathways based on MS1 accurate mass alone, MS/MS were examined for confirmation. Aflatoxin B1 (GNPS cosine 0.95, SIRIUS score 0.96) was detected in every malted sample but was completely absent in all control and dehulled samples (**Figure 5b**). It co-occurred with O-methylsterigmatocystin (GNPS cosine 0.87, SIRIUS score 0.95), its direct biosynthetic precursor, and α-cyclopiazonic acid (GNPS cosine 0.88), a co-produced *A. flavus* mycotoxin (Chang et al., 2009). All three toxins were detected across all nine malted samples while remaining absent in control and dehulled samples. Aflatoxin B1 is a potent hepatocarcinogen (IARC Group 1), and groundnuts and other legumes represent major vectors for agricultural aflatoxin contamination (Adelusi et al., 2026).

To determine whether other malting-specific features originated from fungal contamination, the 59 filtered features with at least five MS2 fragment peaks were queried against public repositories using fastMASST, and matched files were mapped to taxa via microbeMASST and plantMASST (**Figure 5c**). Twenty-four features matched at least one fungal file, and eight passed the fungus-specific filter (≥ 3 fungal files, ≥ 80% of microbial matches fungal, ≤ 2 plant files). Every matched file was then linked to its sample metadata through pan-ReDU, Global FoodOmics, and the dataset records (**Figure S6**). Seven of the eight were detected only in malted samples and matched predominantly fungal cultures, most from a reference set of 28 species in *Aspergillus* section Flavi (MSV000086604): aflatoxin B1, O-methylsterigmatocystin, α-cyclopiazonic acid and four unannotated features. Two of these (feature 574 and feature 580) matched every *Aspergillus*-containing condition, and no other, in a public *Aspergillus*–*Trichoderma*–*Bacillus* co-culture study (MSV000094943), and feature 574 also matched koji-fermented foods such as soy sauce and miso. Koji molds (*A. oryzae* and *A. sojae*) are domesticated relatives of *A. flavus* within section Flavi (Sato et al., 2011; Seidler et al., 2024), so feature 574 is likely a metabolite common to this group rather than an *A. flavus*-specific marker. The eighth, feature 3453, was present in all control and dehulled samples, and its fungal support came from two samples deposited three times; its other matches were mostly plants and animal bile, indicating a role in central metabolism rather than specific to fungi.

Two unannotated fungus-specific features were identified as oxygenated analogs of O-methylsterigmatocystin (C_19_H_14_O_7_ and C_19_H_14_O_8_). These features networked directly with O-methylsterigmatocystin and shared characteristic MS2 fragmentation patterns (**Figure S7a**). The mono-oxygenated analog matched 11-hydroxy-O-methylsterigmatocystin and 6-methoxysterigmatocystin. The di-oxygenated derivative represents a novel structure absent from public databases; *in silico* predictions via BioTransformer and CSI:FingerID ranked a dihydroxylated O-methylsterigmatocystin candidate above all database formulas (MSI Level 3; **Figure S7b**). This feature matched ten section *Flavi* public files (**Figure S7c**) and closely followed the rise of aflatoxin B1 across malted samples. Because these metabolites were identified without analytical standards, absolute concentrations were not quantified relative to regulatory thresholds. However, relative peak intensities indicated that the aflatoxin B1 concentration in malted cream seeds was approximately fourfold lower than in malted red or brown seeds. Germination for 120 h at 28 °C provided favorable temperature and humidity conditions for *A. flavus* growth and aflatoxin biosynthesis (Garcia-Cela et al., 2021), whereas dehulled seeds (soaked but not germinated) exhibited no identifiable fungal-only features. Consequently, routine targeted screening for aflatoxin B1, α-cyclopiazonic acid, and fusaric acid is strongly recommended to ensure food safety in malted Bambara groundnut products.

## 4. Conclusion

The processing method was the principal driver of metabolic variation in the Bambara groundnut metabolome, far exceeding varietal differences. Dehulling and malting induced substantial chemical changes, sharing nearly three-quarters of the class-annotated features that changed significantly with processing (218 of 295). This extensive overlap stems from their common 20 h soak step, which reactivates seed metabolism and likely starts germination, alongside identical drying conditions. The differences between dehulling and malting arose from the physical removal of the testa during dehulling compared to the 120 h incubation under warm and humid germination conditions for malting, which enriched observation of peptides, glycerophospholipids, and isoflavone glycosides while enabling opportunistic fungal growth.

Dehulling effectively eliminated seed coat tannins (such as catechin and procyanidins) that define the pigmentation of red and brown varieties. Although both processes reduced overall flavan-3-ol and flavonol levels, retention of the testa during malting preserved higher residual flavan-3-ol levels relative to dehulled seeds. Isoflavonoid defense metabolites, which seeds produce in the early stages of germination, increased with both treatments. Dehulling favored prenylated forms, induced by the soak, whereas malting favored isoflavone glycosides and modified prenyl forms, which accumulated during the longer germination. Other major secondary metabolite classes, including soyasaponins and kaurane diterpenoids, remained largely stable during processing.

Varietal background primarily dictated the timing of these metabolic transformations. Red seeds lost flavonols predominantly during dehulling, whereas brown seeds lost them during germination. Furthermore, brown seeds induced bio-active coumestans (coumestrol and psoralidin) during the initial soak, whereas red seeds accumulated these compounds only during subsequent germination.

Crucially, malting introduced a prominent fungal metabolite signature across all varieties, attributed mainly to *Aspergillus* species. Metabolic pathway enrichment highlighted aflatoxin biosynthesis exclusively in fungal models across all malted varieties. Spectral matching supports the presence of three key mycotoxins: aflatoxin B1, O-methylsterigmatocystin, and α-cyclopiazonic acid, which were detected in every malted sample, while remaining absent in control and dehulled treatments. Public repository searches via MASST linked these features directly to *Aspergillus* section Flavi reference data. Detection of fusaric acid suggested potential co-occurrence of *Fusarium* species, although no Fusarium pathway was enriched and public data could not attribute it to a source. Among the varieties, malted cream seeds had the lowest aflatoxin B1 signal, about four times lower than red or brown. The mycotoxins were not quantified, so their levels cannot be compared with regulatory limits. Because germinative conditions clearly facilitate fungal contamination, stringent quality monitoring and targeted mycotoxin testing for malted Bambara groundnut seeds is warranted.

This study provides a comprehensive comparative mapping of processing-induced metabolic alterations in Bambara groundnut metabolome, though certain limitations exist. Annotations remain putative (MSI levels 2-3) pending validation with authentic standards. Nevertheless, structural identifications are strongly supported by biosynthetic logic: for instance, aflatoxin B1 co-occurred with its precursor O-methylsterigmatocystin, and the concomitant increase of isoflavonoids alongside their chalcone and flavanone precursors.

Ultimately, each processing strategy presents distinct nutritional and functional trade-offs. Dehulling removes antinutritional tannins to enhance protein digestibility and mineral bioavailability, but concurrently depletes antioxidant flavonols and anthocyanins, particularly in the red variety. Malting enriches flavor-active peptides, isoflavone glycosides, and coumestans, but introduces food safety risks via fungal proliferation under humid germination. Meanwhile, initial soaking acts as a beneficial priming step that induces isoflavonoids, a defense-type response.

Future research should focus on absolute quantification of key functional metabolites, including mycotoxins, isoflavonoids, and condensed tannins, using targeted LC-MS/MS assays with authentic standards. Additionally, time-course sampling during germination will clarify the precise kinetics of metabolic remodeling and fungal proliferation throughout the malting process.

## Supporting information

Supplemental Table 2 descriptions

## Acknowledgments

This research was supported by the Research Foundation – Flanders (FWO G0AGQ24N) and the National Research Foundation (NRF FLA230601112398).

## Data availability

All data are openly available: raw LC-MS/MS files in MassIVE (MSV000104078), the feature-based molecular networking job on GNPS2 (https://gnps2.org/status?task=7b1eb5f6cf16472482e98c2c762d7416), processing files, the MZmine batch file, annotation tables, and code on GitHub (https://github.com/bittremieuxlab/bambara_varieties_processing_study).

## Author contributions

**Alejandro Mendoza Cantu:** conceptualization, data curation, formal analysis, investigation, methodology, software, visualization, writing – original draft, writing – review & editing.

**Motseoa Mariam Lephatsi:** conceptualization, data curation, formal analysis, investigation, methodology, software, visualization, writing – review & editing.

**Oluwaseun Peter Bamidele**: conceptualization, investigation, methodology, writing – review & editing.

**Yusuf Abass Aleshinloye:** investigation, data curation.

**Maserufe Faith Phahlane:** investigation, formal analysis.

**Ntakadzeni Edwin Madala:** formal analysis.

**Ndiko Ludidi:** conceptualization, funding acquisition, resources, writing – review & editing.

**Fidele Tugizimana:** funding acquisition, supervision, conceptualization, investigation, writing – review & editing

**Wout Bittremieux:** conceptualization, funding acquisition, project administration, resources, supervision, writing – review & editing.

**Julia M. Gauglitz:** funding acquisition, supervision, conceptualization, investigation, writing – original draft, writing – review & editing.

## Supplementary Material

**Figure S1.**
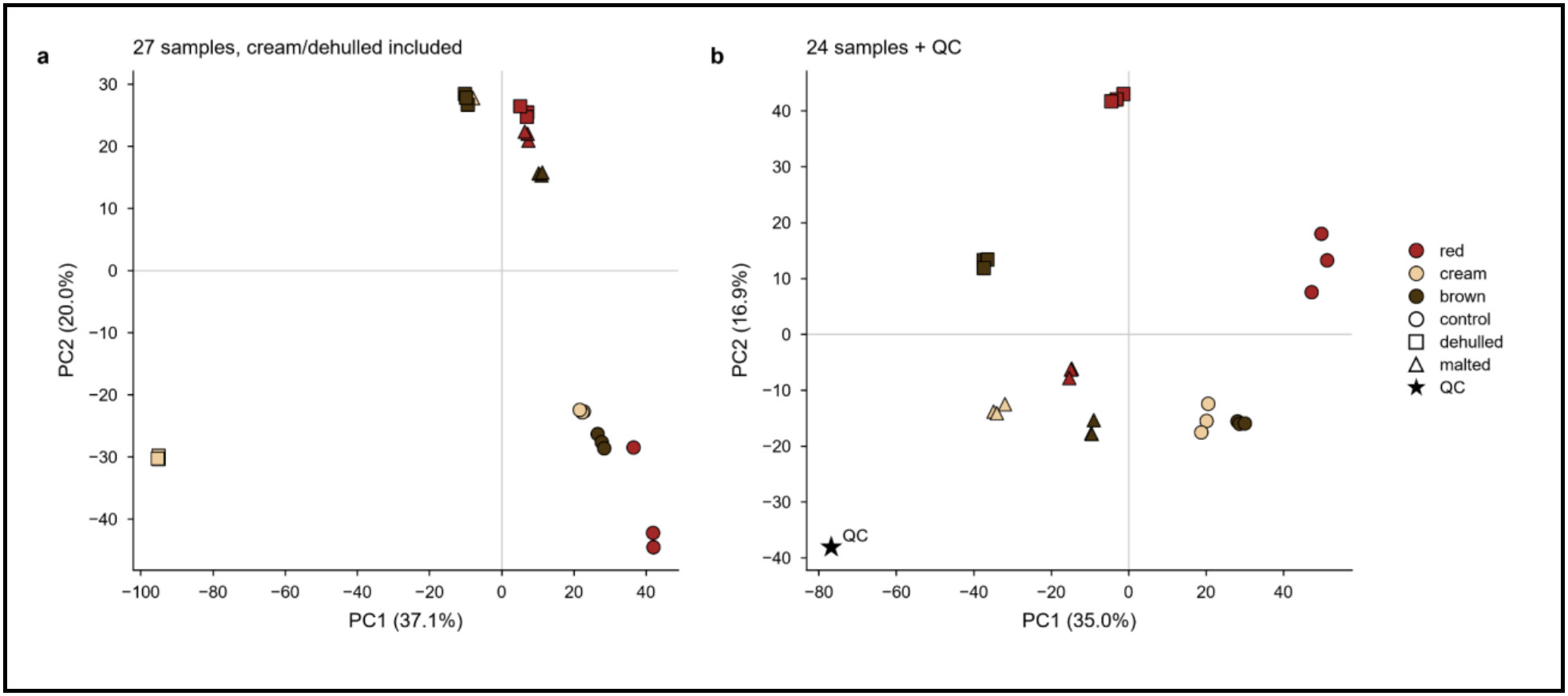
Exclusion of the cream × dehulled group and position of the pooled QC. **(a)** PCA of all 27 samples, including cream × dehulled (3,683 features; PC1 and PC2 explain 37.1% and 20.0% of the variance; QC not included). The cream × dehulled replicates separate from all other groups along PC1, which is why the group was excluded. **(b)** PCA of the 24 retained samples and the pooled QC injection (3,125 features; PC1 and PC2 explain 35.0% and 16.9% of the variance). The QC was a pool of all samples in an acquisition sequence that also included other food matrices, so only about half of the pool was Bambara groundnut. Because unit-variance scaling gives every feature equal weight, small but consistent differences across many low-abundance features place the QC far from the samples. In both panels, features were retained with the same prevalence filter, and data were mean-centered and scaled to unit variance. Color indicates variety; shape indicates treatment.

**Figure S2.**
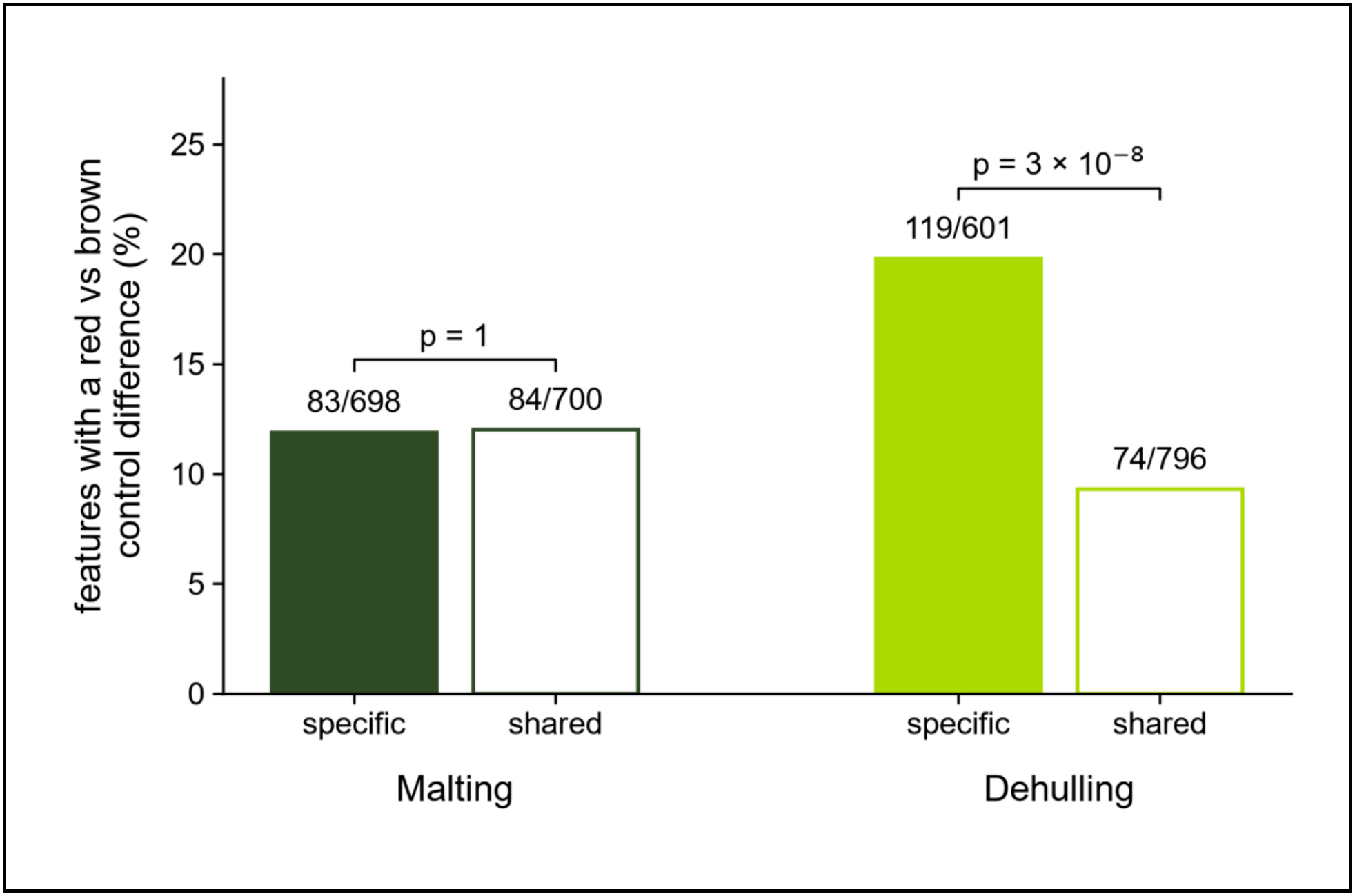
Variety-specific changes and differences between controls. Percentage of features that differ between the red and brown controls, among features changed in one variety only (specific) or in both in the same direction (shared). Differences and changes are q < 0.05 and |log_2_FC| > 1. Cream has no dehulled group. Malting, 83 of 698 specific and 84 of 700 shared features (p = 1); dehulling, 119 of 601 and 74 of 796 (p < 0.001); two-sided Fisher’s exact test.

**Figure S3.**
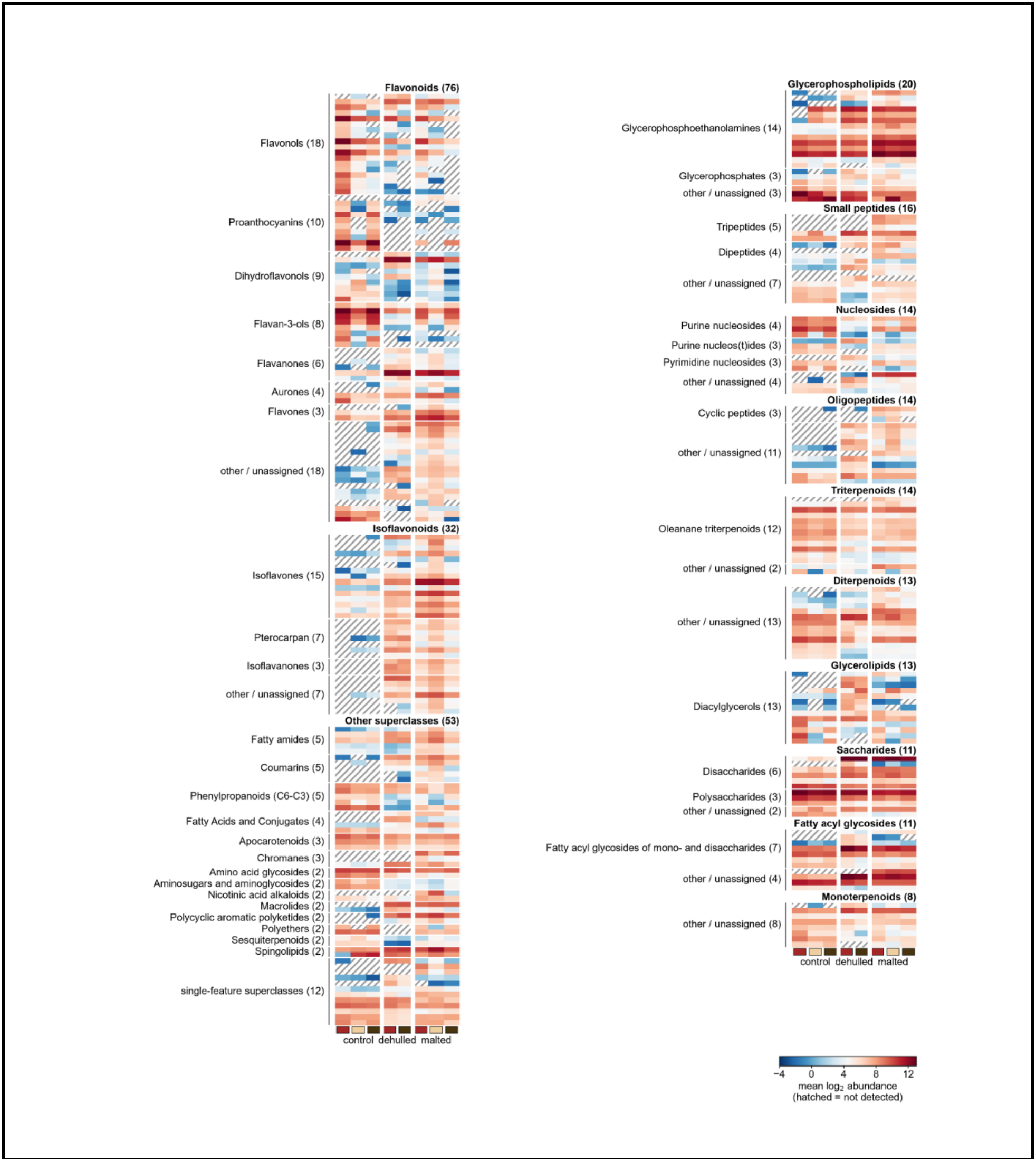
Mean abundance of annotated features by chemical class. Each row is one representative feature, grouped by NPClassifier superclass (bold) and class, with the number of features in parentheses. Columns show the mean log_2_ abundance per group: control (red, cream, brown), dehulled (red, brown) and malted (red, cream, brown). Hatched cells indicate features not detected in that group. Superclasses with a single feature are pooled.

**Figure S4.**
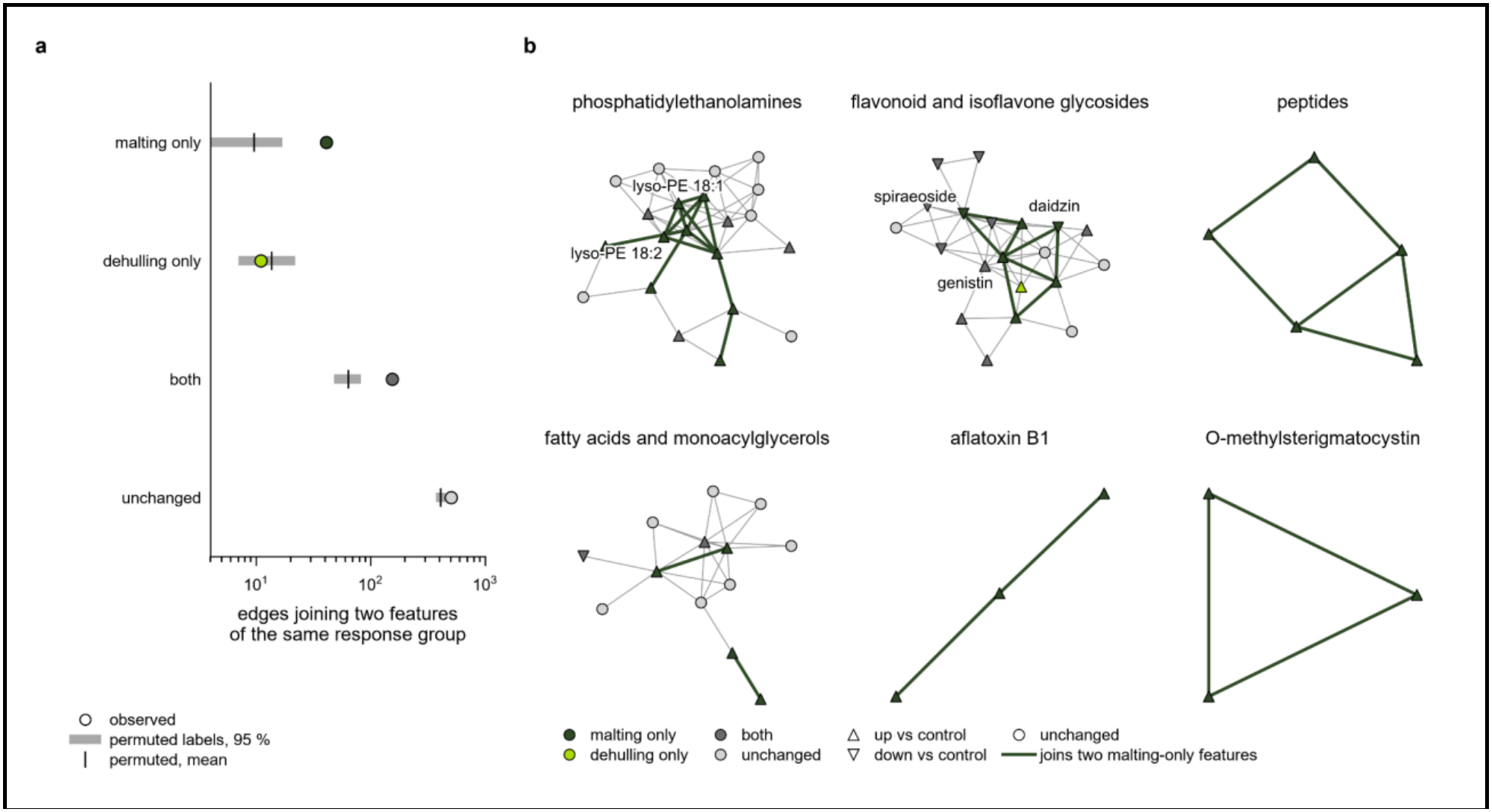
Features changed by malting cluster in the molecular network. **(a)** Number of network edges joining two features of the same response group, compared with 5,000 random permutations of the response labels over the fixed network. Circles show the observed counts; gray bars show the 95% interval of the permuted counts, and ticks their mean; log scale. **(b)** Example molecular families. Node color indicates the response group, and nodes shape the direction of change relative to the control (triangle facing up, up; triangle facing down, down; circle, unchanged). Thick green edges join two features changed by malting only.

**Figure S5.**
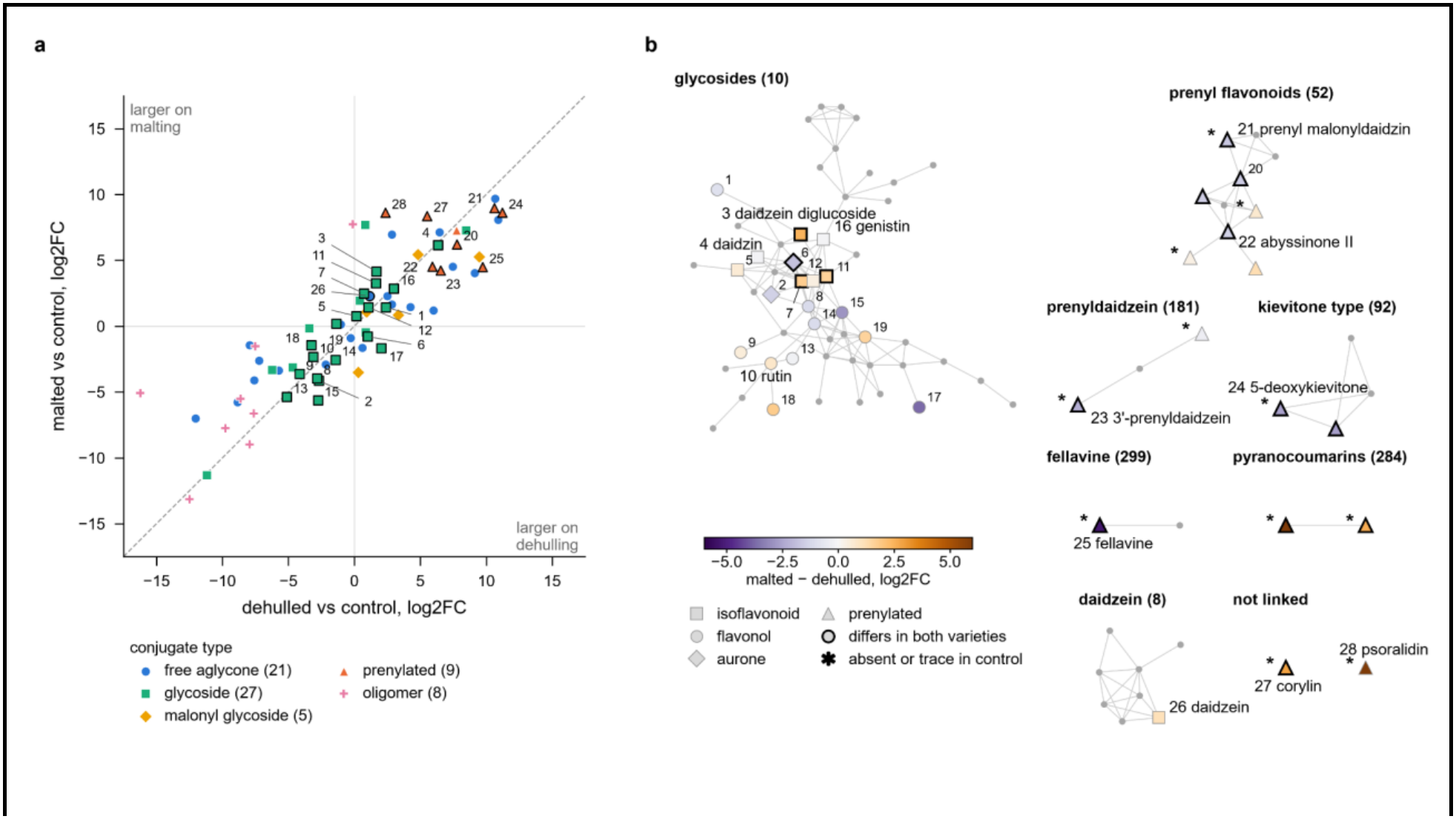
Flavonoid responses by conjugate type. **(a)** log_2_FC after dehulling (x-axis) versus after malting (y-axis), relative to the control, for the 70 flavonoids putatively annotated at MSI level 2, colored by conjugate type. The dashed line marks equal responses to both treatments. Numbered points are shown in (b). **(b)** Molecular families containing the numbered compounds. Nodes are colored by the difference between malted and dehulled samples (log_2_FC; orange, higher after malting; purple, higher after dehulling), and node shape indicates compound class. Bold outlines mark compounds that differed between malted and dehulled samples in both red and brown. Asterisks mark compounds absent or present only in trace amounts in the control. Family names are followed by their network component number; small gray nodes are other family members.

**Figure S6.**
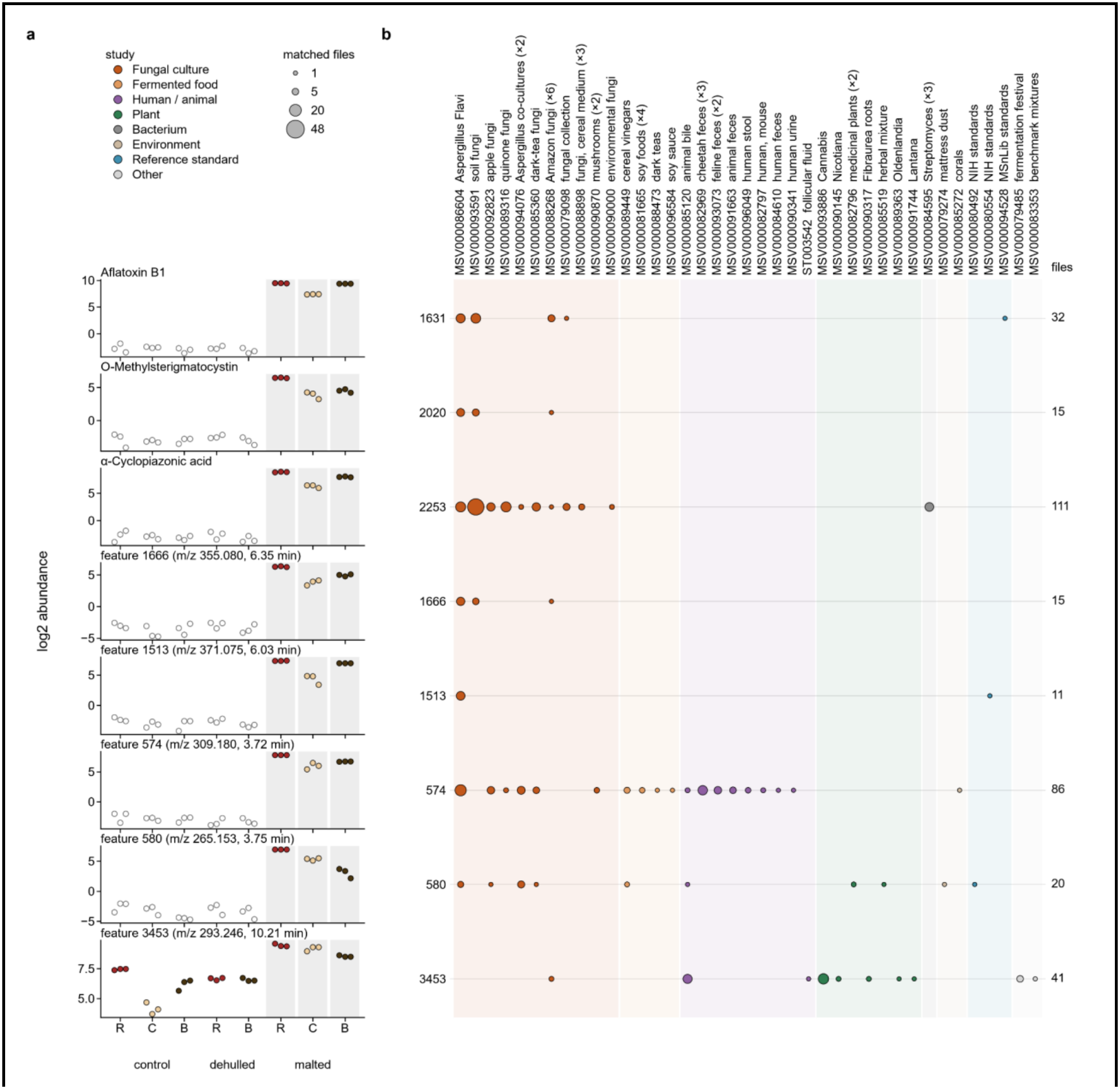
Public occurrences of the eight malting-related features that passed the fungal screen. **(a)** Log₂ abundance in the 24 samples; open points, not detected and imputed. **(b)** Public LC-MS/MS files matching each feature’s MS2 spectrum (fastMASST; cosine ≥ 0.7, ≥ 5 matched peaks), by study; dot area, number of files (repeat deposits counted once); color, sample type from the file or dataset metadata.

**Figure S7.**
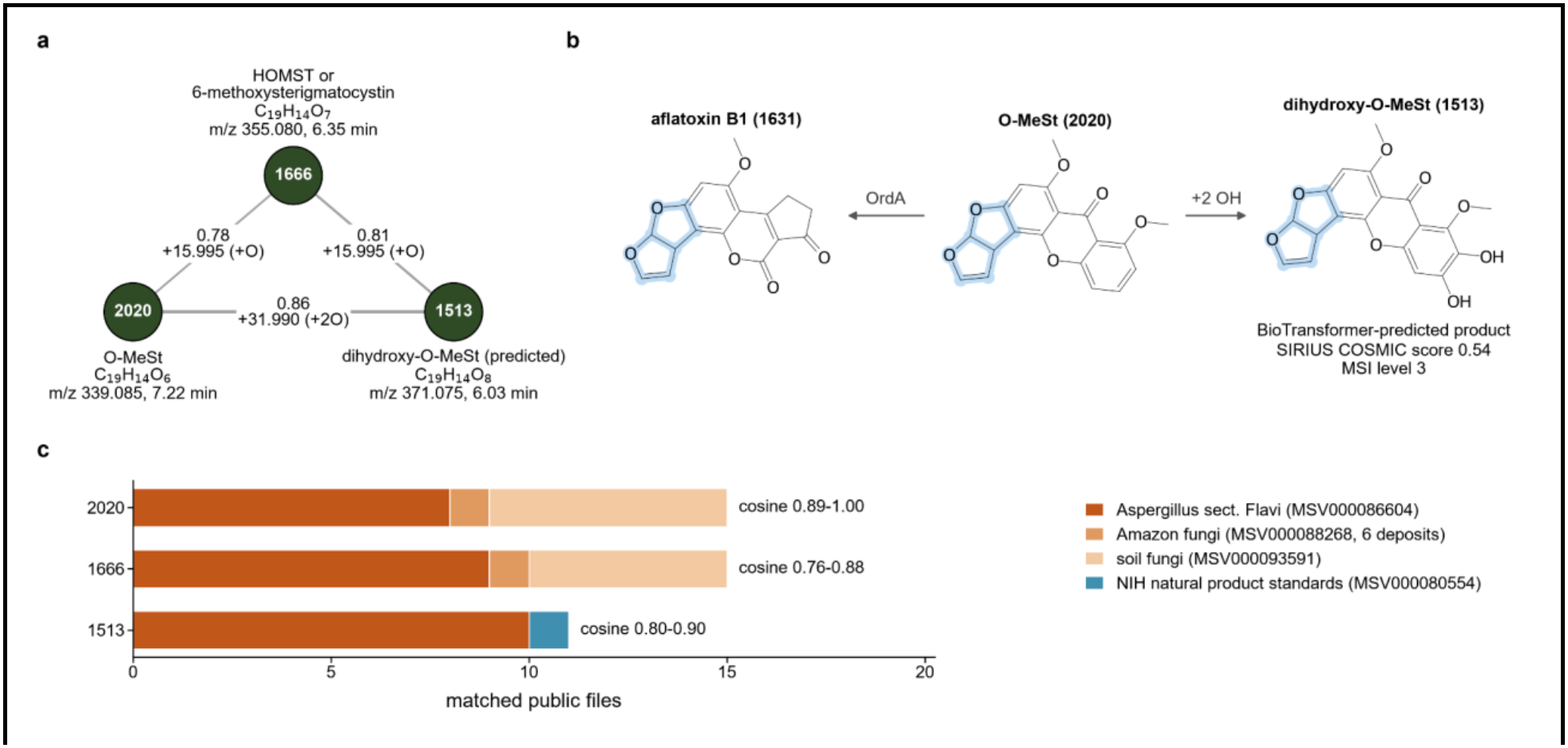
Oxygenated analogs of O-methylsterigmatocystin in malted Bambara groundnut. **(a)** Molecular network subgraph linking O-methylsterigmatocystin (O-MeSt; feature 2020) with features 1666 and 1513. Edges show the cosine score and the precursor mass difference. Feature 1666 (C_19_H_14_O_7_) matches 11-hydroxy-O-methylsterigmatocystin (HOMST) or 6-methoxysterigmatocystin; feature 1513 (C_19_H_14_O_8_) is a putative dihydroxylated O-MeSt. **(b)** Structures of aflatoxin B1 (1631), its biosynthetic precursor O-MeSt (2020), converted by OrdA, and the predicted dihydroxy-O-MeSt (1513; BioTransformer candidate, SIRIUS COSMIC score 0.54, MSI level 3). The shared bisfuran moiety is highlighted. **(c)** Public files matched by fastMASST for each feature, colored by dataset, with the cosine range of the matches.

---

**Table S1.** Numbers of significant features (Welch’s t-test, q < 0.05 and |log_2_FC| > 1; 3,123 features). **(a)** Per pairwise contrast. **(b)** Treatment changes shared across varieties, for malting over red, cream, and brown, and for dehulling over red and brown (cream has no dehulled group).

| **(a)** |  |  |  |
| **Contrast (first vs second)** | **Higher in first** | **Lower in first** | **Total** |
|---|---|---|---|
| Malted vs control, red | 615 | 594 | 1,209 |
| Malted vs control, cream | 850 | 412 | 1,262 |
| Malted vs control, brown | 603 | 300 | 903 |
| Dehulled vs control, red | 573 | 455 | 1,028 |
| Dehulled vs control, brown | 644 | 549 | 1,193 |
| Cream vs red, controls | 142 | 331 | 473 |
| Brown vs red, controls | 83 | 190 | 273 |
| Brown vs cream, controls | 137 | 114 | 251 |
| **(b)** |  |  |  |
| **Features changed vs control** | **Malting (3 varieties)** | **Dehulling (red, brown)** |  |
| Same direction in all varieties, higher | 445 | 454 |  |
| Same direction in all varieties, lower | 170 | 342 |  |
| Significant in ≥ 2 varieties, but not in every variety in the same direction | 435 | 14 |  |
| Red only | 278 | 218 |  |
| Cream only | 296 | – |  |
| Brown only | 77 | 383 |  |

**Table S2.** (separate file, tableS2_features.csv; column definitions in tableS2_features_columns.csv). All 3,123 analyzed features: *m*/*z*, retention time, MS2 availability, correlation group, ion identity and representative, in-source fragment flag, molecular family, merged GNPS2, SIRIUS, and CANOPUS annotations with scores and MSI level, curated names and MS2 notes for the compounds named in the text, detection per group, mean log_2_ abundance per group, and logFC and q for all ten contrasts.

## References

Adebiyi, J. A., Njobeh, P. B., Adebo, O. A., & Kayitesi, E. (2021). Metabolite profile of Bambara groundnut (Vigna subterranea) and dawadawa (an African fermented condiment) investigation using gas chromatography high resolution time-of-flight mass spectrometry (GC-HRTOF-MS). Heliyon, 7(4), e06666. 10.1016/j.heliyon.2021.e06666

Adelusi, O. A., Okechukwu, V. O., Odukoya, J. O., Changwa, R., Aasa, A. O., Oladeji, O. M., Nwulu, N., Kondiah, K., Adebo, O. A., Obadina, A. O., El-Mesery, H. S., De Saeger, S., & Njobeh, P. B. (2026). Mycotoxin contamination in food and feed: Occurrence, co-occurrence, combined impacts on human and animal health, climate change implications, risk assessment, and mitigation strategies. Mycotoxin Research, 42(4), 70. 10.1007/s12550-026-00679-5

Adetokunboh, A. H., Obilana, A. O., & Jideani, V. A. (2022). Enzyme and Antioxidant Activities of Malted Bambara Groundnut as Affected by Steeping and Sprouting Times. Foods, 11(6), 783. 10.3390/foods11060783

Afendi, F. M., Okada, T., Yamazaki, M., Hirai-Morita, A., Nakamura, Y., Nakamura, K., Ikeda, S., Takahashi, H., Altaf-Ul-Amin, Md., Darusman, L. K., Saito, K., & Kanaya, S. (2012). KNApSAcK Family Databases: Integrated Metabolite–Plant Species Databases for Multifaceted Plant Research. Plant and Cell Physiology, 53(2), e1–e1. 10.1093/pcp/pcr165

Alseekh, S., Aharoni, A., Brotman, Y., Contrepois, K., D’Auria, J., Ewald, J., C. Ewald, J., Fraser, P. D., Giavalisco, P., Hall, R. D., Heinemann, M., Link, H., Luo, J., Neumann, S., Nielsen, J., Perez De Souza, L., Saito, K., Sauer, U., Schroeder, F. C.,…Fernie, A. R. (2021). Mass spectrometry-based metabolomics: A guide for annotation, quantification and best reporting practices. Nature Methods, 18(7), 747–756. 10.1038/s41592-021-01197-1

Antar, S. A., Ashour, A., Abdo, W., Khodir, A. E., Sherif, A. E., Qiu, L., & Zaki, A. A. (2024). Anti-tumor effects of Soyasaponin IV as a natural product in Ehrlich ascites carcinoma bearing mice: Modulation of monocyte vascular endothelial growth factor (VEFG) and nuclear factor kappa B (NF-κB) pathways. Arab Journal of Basic and Applied Sciences, 31(1), 71–82. 10.1080/25765299.2023.2296723

Bacon, C. W., Porter, J. K., Norred, W. P., & Leslie, J. F. (1996). Production of fusaric acid by Fusarium species. Applied and Environmental Microbiology, 62(11), 4039–4043. 10.1128/aem.62.11.4039-4043.1996

Beninger, C. W., & Hosfield, G. L. (2003). Antioxidant Activity of Extracts, Condensed Tannin Fractions, and Pure Flavonoids from Phaseolus vulgaris L. Seed Coat Color Genotypes. Journal of Agricultural and Food Chemistry, 51(27), 7879–7883. 10.1021/jf0304324

Bera, I., O’Sullivan, M., Flynn, D., & Shields, D. C. (2023). Relationship between Protein Digestibility and the Proteolysis of Legume Proteins during Seed Germination. Molecules, 28(7), 3204. 10.3390/molecules28073204

Borthwick, A. D., & Da Costa, N. C. (2017). 2,5-diketopiperazines in food and beverages: Taste and bioactivity. Critical Reviews in Food Science and Nutrition, 57(4), 718–742. 10.1080/10408398.2014.911142

Boué, S. M., Carter, C. H., Ehrlich, K. C., & Cleveland, T. E. (2000). Induction of the Soybean Phytoalexins Coumestrol and Glyceollin by *Aspergillus*. Journal of Agricultural and Food Chemistry, 48(6), 2167–2172. 10.1021/jf9912809

Caspi, R., Foerster, H., Fulcher, C. A., Kaipa, P., Krummenacker, M., Latendresse, M., Paley, S., Rhee, S. Y., Shearer, A. G., Tissier, C., Walk, T. C., Zhang, P., & Karp, P. D. (2007). The MetaCyc Database of metabolic pathways and enzymes and the BioCyc collection of Pathway/Genome Databases. Nucleic Acids Research, 36(Database), D623– D631. 10.1093/nar/gkm900

Chandrasekhar, V., Rajan, K., Kanakam, S. R. S., Sharma, N., Weißenborn, V., Schaub, J., & Steinbeck, C. (2025). COCONUT 2.0: A comprehensive overhaul and curation of the collection of open natural products database. Nucleic Acids Research, 53(D1), D634– D643. 10.1093/nar/gkae1063

Chang, P.-K., Ehrlich, K. C., & Fujii, I. (2009). Cyclopiazonic Acid Biosynthesis of Aspergillus flavus and Aspergillus oryzae. Toxins, 1(2), 74–99. 10.3390/toxins1020074

Conroy, M. J., Andrews, R. M., Andrews, S., Cockayne, L., Dennis, E. A., Fahy, E., Gaud, C., Griffiths, W. J., Jukes, G., Kolchin, M., Mendivelso, K., Lopez-Clavijo, A. F., Ready, C., Subramaniam, S., & O’Donnell, V. B. (2024). LIPID MAPS: Update to databases and tools for the lipidomics community. Nucleic Acids Research, 52(D1), D1677–D1682. 10.1093/nar/gkad896

Degtyarenko, K., De Matos, P., Ennis, M., Hastings, J., Zbinden, M., McNaught, A., Alcantara, R., Darsow, M., Guedj, M., & Ashburner, M. (2007). ChEBI: A database and ontology for chemical entities of biological interest. Nucleic Acids Research, 36(Database), D344–D350. 10.1093/nar/gkm791

Doria, E., Pagano, A., Ferreri, C., Larocca, A. V., Macovei, A., Araújo, S. D. S., & Balestrazzi, A. (2019). How Does the Seed Pre-Germinative Metabolism Fight Against Imbibition Damage? Emerging Roles of Fatty Acid Cohort and Antioxidant Defence. Frontiers in Plant Science, 10, 1505. 10.3389/fpls.2019.01505

Dührkop, K., Fleischauer, M., Ludwig, M., Aksenov, A. A., Melnik, A. V., Meusel, M., Dorrestein, P. C., Rousu, J., & Böcker, S. (2019). SIRIUS 4: A rapid tool for turning tandem mass spectra into metabolite structure information. Nature Methods, 16(4), 299–302. 10.1038/s41592-019-0344-8

Dührkop, K., Nothias, L.-F., Fleischauer, M., Reher, R., Ludwig, M., Hoffmann, M. A., Petras, D., Gerwick, W. H., Rousu, J., Dorrestein, P. C., & Böcker, S. (2021). Systematic classification of unknown metabolites using high-resolution fragmentation mass spectra. Nature Biotechnology, 39(4), 462–471. 10.1038/s41587-020-0740-8

Dunkel, A., Köster, J., & Hofmann, T. (2007). Molecular and Sensory Characterization of γ-Glutamyl Peptides as Key Contributors to the Kokumi Taste of Edible Beans (*Phaseolus vulgaris* L.). Journal of Agricultural and Food Chemistry, 55(16), 6712–6719. 10.1021/jf071276u

El Abiead, Y., Strobel, M., Payne, T., Fahy, E., O’Donovan, C., Subramamiam, S., Vizcaíno, J. A., Yurekten, O., Deleray, V., Zuffa, S., Xing, S., Mannochio-Russo, H., Mohanty, I., Zhao, H. N., Caraballo-Rodriguez, A. M., P. Gomes, P. W., Avalon, N. E., Northen, T. R., Bowen, B. P.,…Wang, M. (2025). Enabling pan-repository reanalysis for big data science of public metabolomics data. Nature Communications, 16(1), 4838. 10.1038/s41467-025-60067-y

El Bilali, H., Kiebre, Z., Nanema, R. K., Dan Guimbo, I., Rokka, V.-M., Gonnella, M., Tietiambou, S. R. F., Dambo, L., Nanema, J., Grazioli, F., & Acasto, F. (2024). Mapping Research on Bambara Groundnut (Vigna subterranea (L.) Verdc.) in Africa: Bibliometric, Geographical, and Topical Perspectives. Agriculture, 14(9), 1541. 10.3390/agriculture14091541

*FooDB*. (2026). https://foodb.ca/

Fu, J., Ren, F., Lu, X., Mao, H., Xu, M., Degenhardt, J., Peters, R. J., & Wang, Q. (2016). A Tandem Array of *ent*-Kaurene Synthases in Maize with Roles in Gibberellin and More Specialized Metabolism. Plant Physiology, 170(2), 742–751. 10.1104/pp.15.01727

Gallo, K., Kemmler, E., Goede, A., Becker, F., Dunkel, M., Preissner, R., & Banerjee, P. (2023). SuperNatural 3.0—A database of natural products and natural product-based derivatives. Nucleic Acids Research, 51(D1), D654–D659. 10.1093/nar/gkac1008

Garcia-Cela, E., Verheecke-Vaessen, C., Gutierrez-Pozo, M., Kiaitsi, E., Gasperini, A. M., Magan, N., & Medina, A. (2021). Unveiling the effect of interacting forecasted abiotic factors on growth and aflatoxin B1 production kinetics by Aspergillus flavus. Fungal Biology, 125(2), 89–94. 10.1016/j.funbio.2020.05.003

Gauglitz, J. M., West, K. A., Bittremieux, W., Williams, C. L., Weldon, K. C., Panitchpakdi, M., Di Ottavio, F., Aceves, C. M., Brown, E., Sikora, N. C., Jarmusch, A. K., Martino, C., Tripathi, A., Meehan, M. J., Dorrestein, K., Shaffer, J. P., Coras, R., Vargas, F., Goldasich, L. D.,…Dorrestein, P. C. (2022). Enhancing untargeted metabolomics using metadata-based source annotation. Nature Biotechnology, 40(12), 1774–1779. 10.1038/s41587-022-01368-1

Goku, F., Mainza, N., Changqing, L., Ibrahim, T. S., Adobagna, L. A., Ayensu, I., & Alolga, R. N. (2026). A proteomics–metabolomics approach and mineral content analysis reveal inherent differences in the quality of BAMBARA groundnuts from two geographic regions. Journal of the Science of Food and Agriculture, 106(2), 1050–1061. 10.1002/jsfa.70236

Gomes, P. W. P., Mannochio-Russo, H., Schmid, R., Zuffa, S., Damiani, T., Quiros-Guerrero, L.-M., Caraballo-Rodríguez, A. M., Zhao, H. N., Yang, H., Xing, S., Charron-Lamoureux, V., Chigumba, D. N., Sedio, B. E., Myers, J. A., Allard, P.-M., Harwood, T. V., Tamayo-Castillo, G., Kang, K. B., Defossez, E.,…Dorrestein, P. C. (2024). plantMASST-Community-driven chemotaxonomic digitization of plants. preprint. 10.1101/2024.05.13.593988

Greg Landrum, Paolo Tosco, Ricardo Rodriguez, Brian Kelley, David Cosgrove, Riccardo Vianello, sriniker, Peter Gedeck, Gareth Jones, Dan Nealschneider, Eisuke Kawashima, NadineSchneider, tadhurst-cdd, Niels Maeder, Kevin Boyd, Andrew Dalke, Yakov Pechersky, Matt Swain, Brian Cole,…Katharina Buchthal. (2026). *rdkit/rdkit: 2026_09_2 (Q3 2026) Release* (Version Release_2026_09_2) [Computer software]. Zenodo. 10.5281/ZENODO.23981945

Harris, C. R., Millman, K. J., Van Der Walt, S. J., Gommers, R., Virtanen, P., Cournapeau, D., Wieser, E., Taylor, J., Berg, S., Smith, N. J., Kern, R., Picus, M., Hoyer, S., Van Kerkwijk, M. H., Brett, M., Haldane, A., Del Río, J. F., Wiebe, M., Peterson, P.,…Oliphant, T. E. (2020). Array programming with NumPy. Nature, 585(7825), 357–362. 10.1038/s41586-020-2649-2

Hawkins, C., Xue, B., Yasmin, F., Wyatt, G., Zerbe, P., & Rhee, S. Y. (2025). Plant Metabolic Network 16: Expansion of underrepresented plant groups and experimentally supported enzyme data. Nucleic Acids Research, 53(D1), D1606–D1613. 10.1093/nar/gkae991

Heng, L., Vincken, J., Van Koningsveld, G., Legger, A., Gruppen, H., Van Boekel, T., Roozen, J., & Voragen, F. (2006). Bitterness of saponins and their content in dry peas. Journal of the Science of Food and Agriculture, 86(8), 1225–1231. 10.1002/jsfa.2473

Hoffmann, M. A., Nothias, L.-F., Ludwig, M., Fleischauer, M., Gentry, E. C., Witting, M., Dorrestein, P. C., Dührkop, K., & Böcker, S. (2022). High-confidence structural annotation of metabolites absent from spectral libraries. Nature Biotechnology, 40(3), 411–421. 10.1038/s41587-021-01045-9

Hubert, L., & Arabie, P. (1985). Comparing partitions. Journal of Classification, 2(1), 193–218. 10.1007/BF01908075

Kanehisa, M. (2000). KEGG: Kyoto Encyclopedia of Genes and Genomes. Nucleic Acids Research, 28(1), 27–30. 10.1093/nar/28.1.27

Kim, H. W., Wang, M., Leber, C. A., Nothias, L.-F., Reher, R., Kang, K. B., van der Hooft, J. J. J., Dorrestein, P. C., Gerwick, W. H., & Cottrell, G. W. (2021). NPClassifier: A Deep Neural Network-Based Structural Classification Tool for Natural Products. Journal of Natural Products, 84(11), 2795–2807. 10.1021/acs.jnatprod.1c00399

Krishnamurthy, P., Tsukamoto, C., Takahashi, Y., Hongo, Y., Singh, R. J., Lee, J. D., & Chung, G. (2014). Comparison of saponin composition and content in wild soybean (*Glycine soja* Sieb. And Zucc.) before and after germination. Bioscience, Biotechnology, and Biochemistry, 78(12), 1988–1996. 10.1080/09168451.2014.946389

Lepiniec, L., Debeaujon, I., Routaboul, J.-M., Baudry, A., Pourcel, L., Nesi, N., & Caboche, M. (2006). GENETICS AND BIOCHEMISTRY OF SEED FLAVONOIDS. Annual Review of Plant Biology, 57(1), 405–430. 10.1146/annurev.arplant.57.032905.105252

Li, S., Park, Y., Duraisingham, S., Strobel, F. H., Khan, N., Soltow, Q. A., Jones, D. P., & Pulendran, B. (2013). Predicting Network Activity from High Throughput Metabolomics. PLoS Computational Biology, 9(7), e1003123. 10.1371/journal.pcbi.1003123

Maphosa, Y., Jideani, V. A., & Maphosa, L. (2022). Bambara groundnut production, grain composition and nutritional value: Opportunities for improvements. The Journal of Agricultural Science, 160(6), 448–458. 10.1017/S0021859622000521

Mashau, M. E., Takalani, T., Bamidele, O. P., & Ramashia, S. E. (2025). Elucidation of Nutritional Quality, Antinutrients, and Protein Digestibility of Dehulled and Malted Flours Produced from Three Varieties of Bambara Groundnut (Vigna subterranean). Foods, 14(14), 2450. 10.3390/foods14142450

Mashau, M. E., Takalani, T., Ramashia, S. E., Moyo, N. B., & Bamidele, O. P. (2026). Exploring the effect of dehulling and malting on the antioxidant properties, phenolic composition, and metabolite profile of Bambara groundnut (*Vigna subterranea*) flour obtained from three varieties. Sustainable Food Technology, 10.1039/D5FB00611B.

Matsui, K., & Engelberth, J. (2022). Green Leaf Volatiles—The Forefront of Plant Responses Against Biotic Attack. Plant And Cell Physiology, 63(10), 1378–1390. 10.1093/pcp/pcac117

Mayes, S., Ho, W. K., Chai, H. H., Gao, X., Kundy, A. C., Mateva, K. I., Zahrulakmal, M., Hahiree, M. K. I. M., Kendabie, P., Licea, L. C. S., Massawe, F., Mabhaudhi, T., Modi, A. T., Berchie, J. N., Amoah, S., Faloye, B., Abberton, M., Olaniyi, O., & Azam-Ali, S. N. (2019). Bambara groundnut: An exemplar underutilised legume for resilience under climate change. Planta, 250(3), 803–820. 10.1007/s00425-019-03191-6

McKinney, W. (2010). Data Structures for Statistical Computing in Python. 56–61. 10.25080/Majora-92bf1922-00a

McManus, O. B., Harris, G. H., Giangiacomo, K. M., Feigenbaum, P., Reuben, J. P., Addy, M. E., Burka, J. F., Kaczorowski, G. J., & Garcia, M. L. (1993). An activator of calcium-dependent potassium channels isolated from a medicinal herb. Biochemistry, 32(24), 6128–6133. 10.1021/bi00075a002

Mendoza Cantu, A., Lephatsi, M. M., Aleshinloye, Y. A., Phahlane, M. F., Bamidele, O. P., Madala, N. E., Ludidi, N. N., Bittremieux, W., Gauglitz, J. M., & Tugizimana, F. (2026). Fermentation-induced molecular remodeling in African indigenous tubers: Cassava and cocoyam. Food Chemistry, 532, 151458. 10.1016/j.foodchem.2026.151458

Mongia, M., Yasaka, T. M., Liu, Y., Guler, M., Lu, L., Bhagwat, A., Behsaz, B., Wang, M., Dorrestein, P. C., & Mohimani, H. (2024). Fast mass spectrometry search and clustering of untargeted metabolomics data. Nature Biotechnology, 42(11), 1672–1677. 10.1038/s41587-023-01985-4

Mubaiwa, J., Fogliano, V., Chidewe, C., Bakker, E. J., & Linnemann, A. R. (2018). Utilization of bambara groundnut (Vigna subterranea (L.) Verdc.) for sustainable food and nutrition security in semi-arid regions of Zimbabwe. PLOS ONE, 13(10), e0204817. 10.1371/journal.pone.0204817

Mubaiwa, J., Fogliano, V., Chidewe, C., & Linnemann, A. R. (2017). Hard-to-cook phenomenon in bambara groundnut (*Vigna subterranea* (L.) Verdc.) processing: Options to improve its role in providing food security. Food Reviews International, 33(2), 167–194. 10.1080/87559129.2016.1149864

Nothias, L.-F., Petras, D., Schmid, R., Dührkop, K., Rainer, J., Sarvepalli, A., Protsyuk, I., Ernst, M., Tsugawa, H., Fleischauer, M., Aicheler, F., Aksenov, A. A., Alka, O., Allard, P.-M., Barsch, A., Cachet, X., Caraballo-Rodriguez, A. M., Da Silva, R. R., Dang, T.,…Dorrestein, P. C. (2020). Feature-based molecular networking in the GNPS analysis environment. Nature Methods, 17(9), 905–908. 10.1038/s41592-020-0933-6

Ohta, T., Uto, T., & Tanaka, H. (2021). Effective methods for increasing coumestrol in soybean sprouts. PLOS ONE, 16(11), e0260147. 10.1371/journal.pone.0260147

Ojo, M. A. (2022). Tannins in Foods: Nutritional Implications and Processing Effects of Hydrothermal Techniques on Underutilized Hard-to-Cook Legume Seeds-A Review. Preventive Nutrition and Food Science, 27(1), 14–19. 10.3746/pnf.2022.27.1.14

Ojwang, L. O., Dykes, L., & Awika, J. M. (2012). Ultra Performance Liquid Chromatography–Tandem Quadrupole Mass Spectrometry Profiling of Anthocyanins and Flavonols in Cowpea (*Vigna unguiculata*) of Varying Genotypes. Journal of Agricultural and Food Chemistry, 60(14), 3735–3744. 10.1021/jf2052948

Okafor, J. N. C., Meyer, M., Le Roes-Hill, M., & Jideani, V. A. (2022). Flavonoid and Phenolic Acid Profiles of Dehulled and Whole Vigna subterranea (L.) Verdc Seeds Commonly Consumed in South Africa. Molecules, 27(16), 5265. 10.3390/molecules27165265

Oladimeji, B. M., & Adebo, O. A. (2024). Properties and metabolite profiling of Bambara groundnut flour as affected by different food processing conditions. Applied Food Research, 4(1), 100389. 10.1016/j.afres.2024.100389

Otsuka, Y., Arita, H., Sakaji, M., Yamamoto, K., Kashiwagi, T., Shimamura, T., & Ukeda, H. (2019). Investigation of the formation mechanism of proline-containing cyclic dipeptide from the linear peptide. Bioscience, Biotechnology, and Biochemistry, 83(12), 2355–2363. 10.1080/09168451.2019.1659718

Otto, M., Pretorius, B., Kritzinger, Q., & Schönfeldt, H. (2020). Contamination of freshly harvested Bambara groundnut (Vigna subterranea) seed from Mpumalanga, South Africa, with mycotoxigenic fungi. Journal of Food Safety, 40(6), e12846. 10.1111/jfs.12846

Pedregosa, F., Varoquaux, G., Gramfort, A., Michel, V., Thirion, B., Grisel, O., Blondel, M., Prettenhofer, P., Weiss, R., Dubourg, V., Vanderplas, J., Passos, A., Cournapeau, D., Brucher, M., Perrot, M., & Duchesnay, É. (2011). Scikit-learn: Machine learning in python. Journal of Machine Learning Research, 12(85), 2825–2830.

Quinhone, A., & Ida, E. I. (2015). Profile of the contents of different forms of soybean isoflavones and the effect of germination time on these compounds and the physical parameters in soybean sprouts. Food Chemistry, 166, 173–178. 10.1016/j.foodchem.2014.06.012

Rutz, A., Sorokina, M., Galgonek, J., Mietchen, D., Willighagen, E., Gaudry, A., Graham, J. G., Stephan, R., Page, R., Vondrášek, J., Steinbeck, C., Pauli, G. F., Wolfender, J.-L., Bisson, J., & Allard, P.-M. (2022). The LOTUS initiative for open knowledge management in natural products research. eLife, 11, e70780. 10.7554/eLife.70780

Salim, R., Nehvi, I. B., Mir, R. A., Tyagi, A., Ali, S., & Bhat, O. M. (2023). A review on anti-nutritional factors: Unraveling the natural gateways to human health. Frontiers in Nutrition, 10, 1215873. 10.3389/fnut.2023.1215873

Schmid, R., Heuckeroth, S., Korf, A., Smirnov, A., Myers, O., Dyrlund, T. S., Bushuiev, R., Murray, K. J., Hoffmann, N., Lu, M., Sarvepalli, A., Zhang, Z., Fleischauer, M., Dührkop, K., Wesner, M., Hoogstra, S. J., Rudt, E., Mokshyna, O., Brungs, C.,…Pluskal, T. (2023). Integrative analysis of multimodal mass spectrometry data in MZmine 3. Nature Biotechnology, 41(4), 447–449. 10.1038/s41587-023-01690-2

Schmid, R., Petras, D., Nothias, L.-F., Wang, M., Aron, A. T., Jagels, A., Tsugawa, H., Rainer, J., Garcia-Aloy, M., Dührkop, K., Korf, A., Pluskal, T., Kameník, Z., Jarmusch, A. K., Caraballo-Rodríguez, A. M., Weldon, K. C., Nothias-Esposito, M., Aksenov, A. A., Bauermeister, A.,…Dorrestein, P. C. (2021). Ion identity molecular networking for mass spectrometry-based metabolomics in the GNPS environment. Nature Communications, 12(1), 3832. 10.1038/s41467-021-23953-9

Sharifi-Rad, J., Kamiloglu, S., Yeskaliyeva, B., Beyatli, A., Alfred, M. A., Salehi, B., Calina, D., Docea, A. O., Imran, M., Anil Kumar, N. V., Romero-Román, M. E., Maroyi, A., & Martorell, M. (2020). Pharmacological Activities of Psoralidin: A Comprehensive Review of the Molecular Mechanisms of Action. Frontiers in Pharmacology, 11, 571459. 10.3389/fphar.2020.571459

Shiraiwa, M., Harada, K., & Okubo, K. (1991). Composition and structure of“group B saponin”in soybean seed. Agricultural and Biological Chemistry, 55(4), 911–917. 10.1271/bbb1961.55.911

Simons, R., Vincken, J., Bohin, M. C., Kuijpers, T. F. M., Verbruggen, M. A., & Gruppen, H. (2011). Identification of prenylated pterocarpans and other isoflavonoids in *Rhizopus* spp. Elicited soya bean seedlings by electrospray ionisation mass spectrometry. Rapid Communications in Mass Spectrometry, 25(1), 55–65. 10.1002/rcm.4826

Simons, R., Vincken, J.-P., Roidos, N., Bovee, T. F. H., Van Iersel, M., Verbruggen, M. A., & Gruppen, H. (2011). Increasing Soy Isoflavonoid Content and Diversity by Simultaneous Malting and Challenging by a Fungus to Modulate Estrogenicity. Journal of Agricultural and Food Chemistry, 59(12), 6748–6758. 10.1021/jf2010707

Stasolla, C., Katahira, R., Thorpe, T. A., & Ashihara, H. (2003). Purine and pyrimidine nucleotide metabolism in higher plants. Journal of Plant Physiology, 160(11), 1271–1295. 10.1078/0176-1617-01169

Sud, M., Fahy, E., Cotter, D., Azam, K., Vadivelu, I., Burant, C., Edison, A., Fiehn, O., Higashi, R., Nair, K. S., Sumner, S., & Subramaniam, S. (2016). Metabolomics Workbench: An international repository for metabolomics data and metadata, metabolite standards, protocols, tutorials and training, and analysis tools. Nucleic Acids Research, 44(D1), D463–D470. 10.1093/nar/gkv1042

Sumner, L. W., Amberg, A., Barrett, D., Beale, M. H., Beger, R., Daykin, C. A., Fan, T. W.-M., Fiehn, O., Goodacre, R., Griffin, J. L., Hankemeier, T., Hardy, N., Harnly, J., Higashi, R., Kopka, J., Lane, A. N., Lindon, J. C., Marriott, P., Nicholls, A. W.,…Viant, M. R. (2007). Proposed minimum reporting standards for chemical analysis: Chemical Analysis Working Group (CAWG) Metabolomics Standards Initiative (MSI). Metabolomics, 3(3), 211–221. 10.1007/s11306-007-0082-2

Tee, A. J., Lim, Y. S., Brameld, J. M., Massawe, F., Parr, T., & Salter, A. M. (2023). Fermentation technology enhances the nutritional quality of underutilized Bambara groundnut – a review. Food Biotechnology, 37(2), 106–135. 10.1080/08905436.2023.2201307

Tsamo, A. T., Ndibewu, P. P., & Dakora, F. D. (2018). Phytochemical profile of seeds from 21 Bambara groundnut landraces via UPLC-qTOF-MS. Food Research International, 112, 160–168. 10.1016/j.foodres.2018.06.028

Virtanen, P., Gommers, R., Oliphant, T. E., Haberland, M., Reddy, T., Cournapeau, D., Burovski, E., Peterson, P., Weckesser, W., Bright, J., Van Der Walt, S. J., Brett, M., Wilson, J., Millman, K. J., Mayorov, N., Nelson, A. R. J., Jones, E., Kern, R., Larson, E.,…Vázquez-Baeza, Y. (2020). SciPy 1.0: Fundamental algorithms for scientific computing in Python. Nature Methods, 17(3), 261–272. 10.1038/s41592-019-0686-2

Wang, M., Jarmusch, A. K., Vargas, F., Aksenov, A. A., Gauglitz, J. M., Weldon, K., Petras, D., Da Silva, R., Quinn, R., Melnik, A. V., Van Der Hooft, J. J. J., Caraballo-Rodríguez, A. M., Nothias, L. F., Aceves, C. M., Panitchpakdi, M., Brown, E., Di Ottavio, F., Sikora, N., Elijah, E. O.,…Dorrestein, P. C. (2020). Mass spectrometry searches using MASST. Nature Biotechnology, 38(1), 23–26. 10.1038/s41587-019-0375-9

White, C. S., & Dilger, R. N. (2024). Immunomodulatory potential of dietary soybean-derived saponins. Journal of Animal Science, 102, skae349. 10.1093/jas/skae349

Wishart, D. S., Tian, S., Allen, D., Oler, E., Peters, H., Lui, V. W., Gautam, V., Djoumbou-Feunang, Y., Greiner, R., & Metz, T. O. (2022). BioTransformer 3.0—A web server for accurately predicting metabolic transformation products. Nucleic Acids Research, 50(W1), W115–W123. 10.1093/nar/gkac313

Yates, P. S., Roberson, J., Ramsue, L. K., & Song, B.-H. (2021). Bridging the Gaps between Plant and Human Health: A Systematic Review of Soyasaponins. Journal of Agricultural and Food Chemistry, 69(48), 14387–14401. 10.1021/acs.jafc.1c04819

Yu, X., Li, A., & Li, W. (2015). How membranes organize during seed germination: Three patterns of dynamic lipid remodelling define chilling resistance and affect plastid biogenesis. Plant, Cell & Environment, 38(7), 1391–1403. 10.1111/pce.12494

Zuffa, S., Schmid, R., Bauermeister, A., P. Gomes, P. W., Caraballo-Rodriguez, A. M., El Abiead, Y., Aron, A. T., Gentry, E. C., Zemlin, J., Meehan, M. J., Avalon, N. E., Cichewicz, R. H., Buzun, E., Terrazas, M. C., Hsu, C.-Y., Oles, R., Ayala, A. V., Zhao, J., Chu, H.,…Dorrestein, P. C. (2024). microbeMASST: A taxonomically informed mass spectrometry search tool for microbial metabolomics data. Nature Microbiology, 9(2), 336–345. 10.1038/s41564-023-01575-9

